# Charge-Dependent Sorption Controls the Bioavailability and Biotransformation of PFAA Precursors in AFFF-Impacted Solids

**DOI:** 10.64898/2026.12.07.770974

**Authors:** Anna-Ricarda Schittich, Hyun Yoon, Leyan Peng, Fuhar Dixit, Tae-Kyoung Kim, Olivia Wang, Fanshu Geng, Damian E. Helbling, Christopher I. Olivares, David L. Sedlak, Lisa Alvarez-Cohen

**Author notes:** Equal first author contribution (Anna-Ricarda Schittich, Hyun Yoon). **Correspondence:** Lisa Alvarez-Cohen.

## Abstract

Perfluoroalkyl acid (PFAA) precursors that are retained at sites impacted by aqueous film-forming foam (AFFF) can serve as long-term PFAA sources through biotransformation. However, the role of sorption in controlling precursor biotransformation remains poorly understood. This study investigates this relationship for two precursors previously shown to undergo biotransformation: the anionic 6:2 fluorotelomer thioether amido sulfonate (FtTAoS, Ansulite AFFF) and the zwitterionic N-dimethyl ammonio propyl perfluorohexane sulfonamide (AmPr-FHxSA, Peterson Bucket AFFF). Both precursors were sorbed to synthetic solids as part of their respective AFFF formulations prior to microcosm experiments (solid-to-liquid ratio: 0.1 g mL^-1^). 6:2 FtTAoS desorbed into the aqueous phase and underwent near-complete biotransformation (<3% remaining) without measurable PFAA formation; instead, the Total Oxidizable Precursor (TOP) assay and suspect screening indicated transformation into oxidized precursors. In contrast to 6:2 FtTAoS, >99% of AmPr-FHxSA remained solid-associated after 308 days. Minor biotransformation was indicated by trace accumulation of perfluorohexanesulfonamide (FHxSA, <1% of parent mass), despite substantial transformation in enrichment cultures without pre-loaded solids. These contrasting biotransformation outcomes are consistent with contrasting *K*_d_ values (2100 ± 48 L kg^-1^ for AmPr-FHxSA vs. 9.2 ± 1.1 L kg^-1^ for 6:2 FtTAoS) and illustrate how charge-dependent sorption can influence precursor bioavailability at AFFF-impacted sites.

**TOC Graphic:** 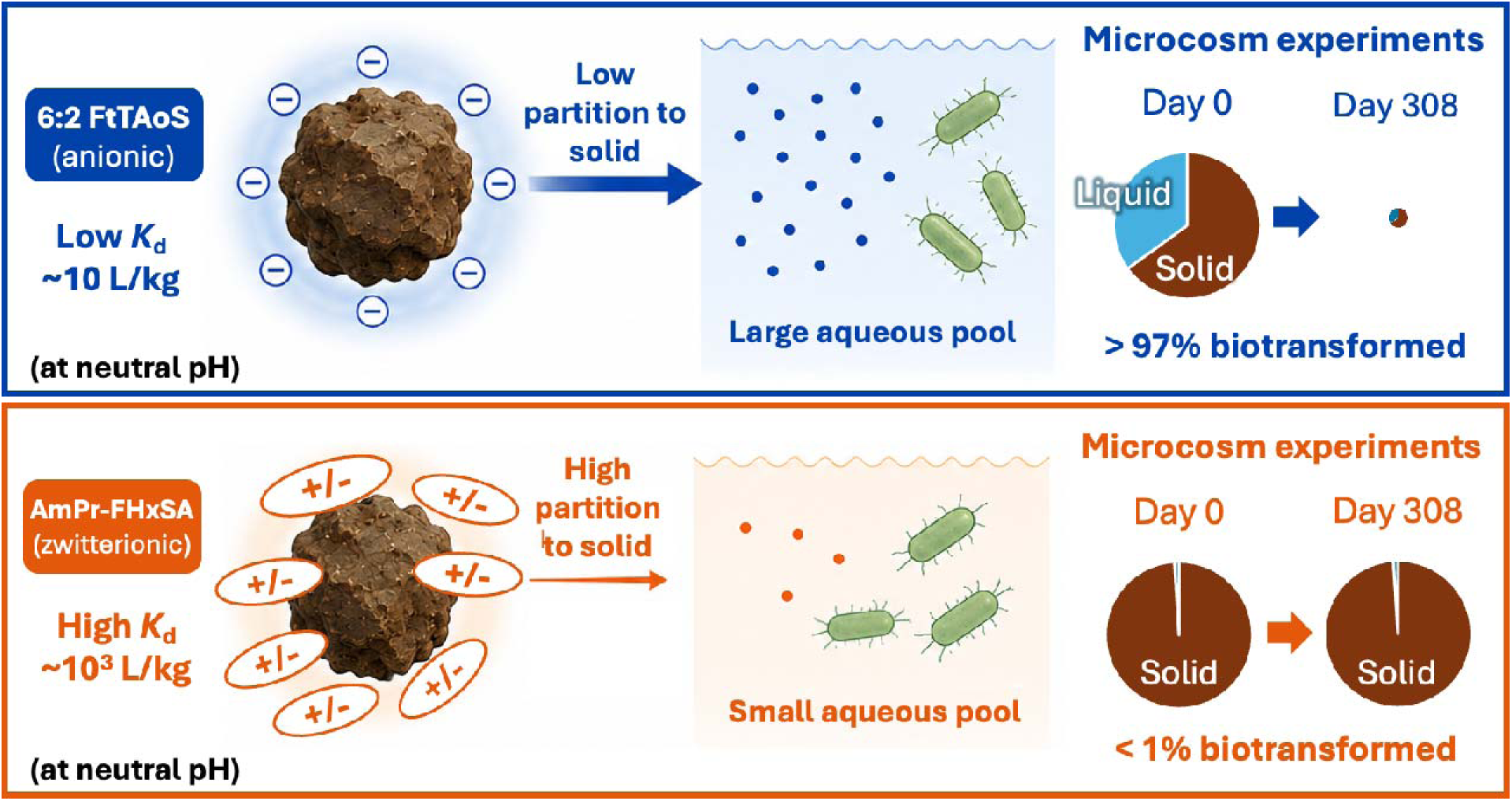

**Synopsis:** PFAA precursor fate is governed by the interplay of sorption and biotransformation processes, with head group charge influencing sorption-driven bioavailability and biotransformation.

## INTRODUCTION

Per- and polyfluoroalkyl substances (PFAS) are widespread environmental contaminants of concern because of their high persistence and toxicity.^1–6^ A major source of PFAS release into subsurface environments is aqueous film-forming foam (AFFF), a substance that is widely used in firefighting.^7,8^ AFFF formulations are complex surfactant formulations containing both terminal perfluoroalkyl acids (PFAAs) and polyfluorinated PFAA precursors.^8^ PFAA precursors are prominent in many AFFF formulations and can persist in AFFF-impacted environments, where they can be biotransformed into PFAAs.^6,9,10^ These precursor reservoirs can thus act as long-term sources of PFAAs,^11^ some of which are associated with adverse health effects and are subject to regulation and remediation efforts.^6^ Predicting precursor biotransformation is therefore critical for assessing the long-term environmental burden of PFAA releases. Yet such predictions remain challenging because precursors contain headgroups with diverse charge characteristics that strongly influence their sorption and, in turn, their bioavailability.^12,13^

Precursor biotransformation proceeds primarily through the non-fluorinated headgroup, while the perfluorinated tail is largely conserved.^14,15^ Although intrinsic transformability varies among precursors depending on headgroup structure,^16,17^ numerous laboratory studies have demonstrated the biotransformation of precursors in soil and sediment microcosms.^14,15,18^ For example, fluorotelomer (Ft)-based precursors, such as 6:2 fluorotelomer sulfonate (6:2 FtS) and 6:2 FtTAoS, readily biotransform to terminal PFAAs under aerobic conditions within 30-60 days in soil microcosms.^15,19^ Similarly, several electrochemical fluorination (ECF)-based AFFF precursors, including AmPr-FHxSA and TAmPr-FHxSA, can undergo aerobic transformation to PFAAs in laboratory microcosm studies.^18,20^ Yet numerous studies have reported persistence and accumulation of precursors at contaminated field sites,^4,21,22^ suggesting that laboratory observations do not fully capture the factors governing their environmental biotransformation.

Precursor-specific sorption offers one explanation for this discrepancy. Sorption of PFAS generally increases with perfluoroalkyl chain length,^23,24^ but the non-fluorinated moiety also influences sorption.^23,25^ Headgroup charge can, for instance, result in electrostatic interactions of precursors with charged soil surfaces.^24–27^ PFAAs are anionic under most environmentally relevant conditions due to their low p*K*_a_ values.^28,29^ In contrast, precursors contain diverse ionizable headgroups, including sulfonamide, amine, and sulfonate moieties, which render them anionic, cationic, or zwitterionic depending on solution pH.^27,30^ AmPr-FHxSA, for example, bears an internal sulfonamide (p*K*_a_ = 6.22 ± 0.04, determined experimentally for FHxSA^31^) and a terminal tertiary amine (predicted p*K*_a_ > 10),^20^ and is therefore cationic or zwitterionic across environmental pH.^20^ In contrast, 6:2 FtTAoS carries a sulfonate headgroup and remains anionic under environmentally relevant pH conditions.^8,32^ Numerous researchers have reported stronger retention of zwitterionic than anionic precursors in environmental solids, likely because electrostatic repulsion from negatively charged surfaces limits anion sorption.^24,33–36^ However, the extent of sorption also depends on soil composition. For instance, negatively charged particles such as organic matter tend to repel anions.^13,24^ In contrast, iron-containing minerals, such as goethite, tend to be positively charged, sorbing anionic precursors more strongly, whereas zwitterionic species are comparatively unaffected. Precursor sorption is therefore influenced by the combination of headgroup charge and soil composition. The resulting solid–water partitioning can influence precursor bioavailability and their subsequent susceptibility to biotransformation.

Whether sorption limits bioavailability depends on the microbial process involved. In some cases, sorption can enhance biotransformation by concentrating compounds at soil or biofilm surfaces where biotransformation is facilitated by proximity to a capable microbial community.^37^ However, across diverse contaminant classes, sorption, driven by hydrophobic partitioning or electrostatic interactions, is generally associated with reduced bioavailability and thus with slower biotransformation.^38–42^ This trend has been examined for decades in pesticide–soil systems, where transformation has in many cases been limited by the desorbable fraction rather than by microbial capacity,^37,43,44^ highlighting the greater accessibility of freely dissolved compounds to degraders.^27,45^ For PFAA precursors, sorption is often proposed as a factor contributing to limited biotransformation, with differences between precursors linked to their headgroup charge.^16,46^ However, PFAS biotransformation studies commonly use environmental solids, such as contaminated soils or wastewater sludge, in which the extent of precursor sorption is a property of the matrix rather than an imposed condition.^15,16,18^ This setup makes it difficult to systematically assess how sorption influences biotransformation.

In this study, we combined sorption and biotransformation experiments, treating sorption as a defined property. We conducted microcosm experiments with AFFF formulations containing two labile PFAA precursors with distinct charges: the anionic 6:2 FtTAoS and the zwitterionic AmPr-FHxSA.^15,18^ Prior to biotransformation, the AFFF formulations were loaded onto synthetic solid mixtures (i.e., mixtures of sand, goethite and peat) designed to promote precursor-specific sorption. Equilibrium binding experiments were used to further quantify precursor sorption. This approach was used to systematically evaluate how precursor charge and sorption affect biotransformation, providing quantitative insights for predicting precursor fate under environmentally relevant conditions.

## MATERIALS AND METHODS

### Materials

All chemicals and materials used in this study were of the highest commercially available purity unless otherwise noted. Microcosm experiments were conducted with two AFFF formulations containing the target PFAA precursors: the fluorotelomer-based Ansulite AFFF, containing 6:2 FtTAoS, and the electrochemical fluorination (ECF)-based Peterson Bucket AFFF, containing AmPr-FHxSA. Ansulite and Peterson Bucket AFFF were provided by Dr. Jennifer Field (Oregon State University) and Dr. Christopher Higgins (Colorado School of Mines), respectively. AFFF characteristics are further described in the Supporting Information (**SI**, **Text S1** and **Table S1)**.

### Preparation of AFFF-loaded Solids

Synthetic solid mixtures were loaded with Ansulite or Peterson Bucket AFFF using the compositions that most strongly retained the respective target precursors in our previous study.^13^ The selected compositions were Sand + Peat + Goethite (65:30:5, w/w) for Ansulite AFFF and Sand + Peat (70:30, w/w) for Peterson Bucket AFFF. Each mixture was equilibrated with 150-fold-diluted AFFF in synthetic freshwater (pH 8) for 7 days, subsequently eluted in a column setup with 150 mL synthetic freshwater to simulate groundwater flushing, and then air-dried and homogenized (**Figure S1**). The precursor mass remaining sorbed after elution constituted the input to the microcosm experiments. Their concentrations were determined following extraction from the solids. Solid loading and elution processes are described in detail in the **SI** (**Text S2**).

### Enrichment Establishment

An aerobic enrichment culture (300 mL) was prepared from coastal saltmarsh sediment (Emeryville, CA; 10% w/w) in mineral salts medium in a 1 L serum bottle (30 °C, 60 rpm; **SI, Text S3, Table S2**). The culture was amended with 10³-fold-diluted Ansulite to maintain PFAS exposure during enrichment. Dissolved oxygen was regularly monitored and supplemented to maintain aerobic conditions. The culture served as the microbial inoculum for microcosm experiments with both Ansulite AFFF and Peterson Bucket AFFF.

A second enrichment culture was established under the same conditions but amended with 10³-fold-diluted Peterson Bucket AFFF (**SI**, **Text S3**). Together with the Ansulite AFFF enrichment, the two cultures served as solution-phase counterparts to the respective microcosm experiments, in which precursors were delivered pre-sorbed to synthetic solids. Additionally, a separate small-volume enrichment culture amended with pure 6:2 FtTAoS (100 µg L^-1^) was prepared as a reference to help assess whether transformation products detected in the Ansulite AFFF microcosms originated from 6:2 FtTAoS.

### Microcosm Experiments

Two microcosm experiments were conducted, one with Ansulite-loaded solids and one with Peterson Bucket-loaded solids (**Figure 1**). All microcosms were prepared in autoclaved 160 mL glass serum vials sealed with butyl rubber stoppers and aluminum crimp caps. For each experiment, one continuous and one sacrificial set were prepared at the same solid-to-liquid ratio (0.1 g mL^-1^), and all microcosms were spiked with diethylene glycol monobutyl ether (DGBE, 123 µM) as the primary carbon source. The continuous set contained 3 g of AFFF-loaded solids, 27 mL of mineral salt medium, and 3 mL of enrichment culture and was incubated at 30 °C on an orbital shaker (60 rpm) with repeated sampling over 308 days. The sacrificial set contained 1 g of solids, 9 mL of medium, and 1 mL of culture and was processed immediately after assembly to establish the initial precursor distribution (day 0).

**Figure 1.**
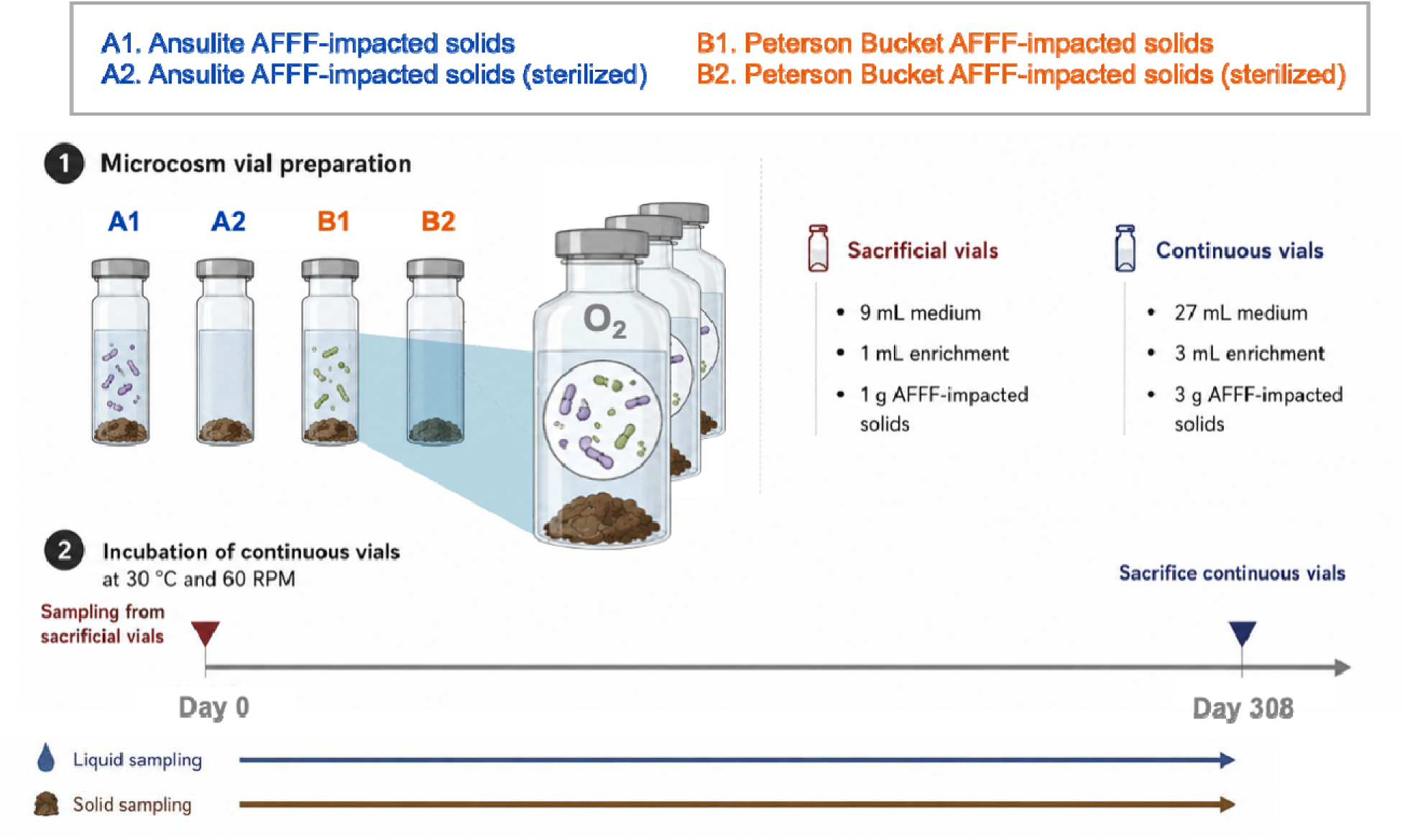
Schematic diagram of microcosms assembled with AFFF-loaded solids and a microbial enrichment acclimated to 6:2 FtTAoS. Sacrificial vials were subjected to the analysis of sorption to vials and mixed-mode SPE to close the mass balance. Continuous vials were subjected to both liquid and solid sampling (308 days).

Each experiment included live treatments and abiotic controls in triplicate (conditions A1-B2 in **Figure 1**). To prepare abiotic controls, the microbial inocula were autoclaved and mixed with AFFF-impacted solids and sterile filtered mineral salts medium, followed by 30 mM sodium azide-amendment.^15^ Solids were not autoclaved to protect matrix and precursor integrity. However, this selective addition of sodium azide to abiotic controls introduced an ionic strength difference relative to live treatments, which may have altered sorption of PFAS to the solids.

DGBE was re-dosed to continuous microcosms at 123 µM every two to three weeks to maintain excess carbon. Headspace oxygen was monitored by gas chromatography with thermal conductivity detection (GC-TCD; Hewlett Packard 5890 Series II) as described previously,^18^ and replenished with pure O_2_ as needed to maintain ∼15-24% O_2_ (**SI, Figure S2**). Microbial activity was monitored periodically in all continuous microcosms using a luminescence-based adenosine triphosphate (ATP) assay (Promega BacTiter-Glo™, **SI**, **Text S4, Figure S3**).

### Sampling Procedure and Preparation

Sacrificial microcosms were dismantled and processed on day 0. The slurry (10 mL per vial) was centrifuged (8,000×g, 10 min) to separate aqueous and solid phases, and the emptied vials were rinsed with 3 mL of each neutral, basic, and acidic methanol (9 mL total) to recover glass-sorbed PFAS (**SI, Text S5**). All fractions were stored at −20 °C until processing. PFAS were extracted from the solid fraction with basic and acidic methanol as described previously.^13,36^ A subsample of each fraction was analyzed directly by liquid chromatography–tandem mass spectrometry (LC–MS/MS) and an additional subsample was subjected to the total oxidizable precursor (TOP) assay before LC-MS/MS analysis to capture precursors not covered by targeted analysis. For the solid extracts and rinsates, methanol was evaporated after the sodium hydroxide-spike under nitrogen^47^ and the residue was resuspended in water prior to the TOP assay (**SI**, **Text S5**). Because the rinsates contained substantial amounts of residual solids, rinsate and solid concentrations were summed during data analysis and are reported as solid-associated PFAS.

For continuous microcosms, 1 mL of slurry was sampled at 9 time points over 308 days (Day 7, 28, 49, 70, 91, 112, 168, 210, 308). The samples were centrifuged (20,000 ×g, 10 min) to separate aqueous and solid phases. Both fractions were processed and analyzed as described above, except that the solid phase (∼0.1 g per replicate) was pooled across triplicates to obtain sufficient mass for PFAS extraction, with solvent volumes scaled to solid mass (**SI**, **Text S5)**. At day 308, the remaining microcosm contents were sacrificed and processed as described above. The total oxidizable precursor (TOP) assay was performed only on Day 0 and Day 308.

### Batch Sorption Experiments

To place the microcosm results in an environmental context, we determined solid-water distribution coefficients (*K*_d_) for 6:2 FtTAoS across solid compositions representative of soils and sediments, as systematic data for this precursor are scarce. For AmPr-FHxSA, the microcosm results were compared with previously reported *K*_d_ values.^23^

Six solid mixtures were prepared in which either organic carbon (Pahokee peat; 1, 2, or 3% w/w) or iron oxide (goethite; 1, 3, or 5% w/w) content was varied, with sand making up the remaining fraction; 100% sand served as the control. Each solid mixture was equilibrated in synthetic freshwater (pH 8) at four 6:2 FtTAoS concentrations (10-250 µg L^-1^) to assess concentration dependence (**SI**, **Text S6**). Batch reactors containing 0.3 g solids in 3 mL were sampled over 120 h to confirm equilibration. Aqueous 6:2 FtTAoS concentrations were quantified in triplicate, and *K*_d_ values and Freundlich parameters were determined as described in the **SI**, **Text S6, Tables S4-S5**. Additionally, *K*_d_ values were determined for the microcosm solids using the abiotic controls.

### Targeted PFAS Analysis by LC-MS/MS

All PFAAs and precursors quantified in this study were analyzed by LC-MS/MS with an Agilent 1260 Infinity II HPLC coupled to an Agilent 6470B triple quadrupole mass spectrometer. Analytes were separated by reversed-phase chromatography with a gradient solvent method as described previously.^12,13,48^ Prior to analysis, samples were adjusted to 50:50 methanol:water and spiked with isotopically labeled internal standards (2 µg L^-1^). Further analytical details and QA/QC parameters are provided in the **SI** (**Tables S6** and **S7**).

### HRMS Suspect Screening

Suspect screening was conducted for 6:2 FtTAoS, which showed substantial biotransformation, to identify transformation products not included in the targeted method. Samples from the Ansulite microcosms (Days 0 and 308; biotic and abiotic; *n* = 3) and from the pure 6:2 FtTAoS enrichment culture (Days 1 and 32; *n* = 1 per time point) were analyzed by liquid chromatography-high-resolution mass spectrometry (LC-HRMS; **Text S7**). Samples were analyzed on an LTQ-Orbitrap XL (Thermo Fisher Scientific) coupled with an Agilent 1200 Series HPLC system in negative electrospray ionization mode. Full-scan MS1 spectra were acquired in the Orbitrap, and data-dependent MS2 spectra were acquired by collision-induced dissociation in the linear ion trap (**Table S8**). Data were processed in Xcalibur 2.0.7 and MZmine 4.8.30.^49^ The suspect list was compiled from literature-reported aerobic biotransformation pathways of 6:2 FtTAoS and included related *n*:2 fluorotelomer homologues. Candidate features were evaluated using accurate mass, isotope patterns, retention behavior, CF_2_-based Kendrick mass defect analysis, and available MS/MS evidence (**Text S7)**. Identification confidence was assigned according to Charbonnet *et al.* (2022).^50^ Compounds for which authentic standards were available (6:2 FtTAoS, 6:2 FtS, and PFCAs) were identified and quantified by targeted LC-MS/MS (Level 1a); all other annotations are Level 3 tentative candidates (**Table S9**). Because no standards were available for the Level 3 candidates, MS1 peak areas were used to describe relative within-compound signal trends, not concentrations or transformation yields (**Text S7**).^51–53^

### Statistical Analysis

Pairwise comparisons of measurements between Day 0 and Day 308 were performed using two-tailed Student’s *t*-tests. Statistical significance was defined as *p* < 0.05.

## RESULTS AND DISCUSSION

### Charge-Dependent Sorption and Biotransformation

Consistent with previous findings,^15,18,54^ both 6:2 FtTAoS and AmPr-FHxSA underwent biotransformation in enrichment cultures (**Figure S4**), in which the AFFF formulations were added directly to the cultures rather than pre-sorbed onto synthetic solids.

To investigate how sorption influenced precursor biotransformation, microcosm experiments were conducted with synthetic solids loaded with either Ansulite or Peterson Bucket AFFF. All microcosms exhibited microbial activity throughout the experimental period of 308 days, as shown by oxygen consumption and ATP measurements (**Figures S2** and **S3**). No microbial activity was detected in the abiotic controls.

At the beginning of the experiment, solid-associated concentrations of 6:2 FtTAoS, the predominant precursor in Ansulite AFFF, were 198 ± 9.6 nmol F_org_/vial in biotic samples and 219 ± 50 nmol F_org_/vial in abiotic controls (*n* = 3 each). For experiments with Peterson Bucket AFFF, concentrations of the target precursor, AmPr-FHxSA, were 285 ± 60 nmol F_org_/vial in biotic samples and 270 ± 110 nmol F_org_/vial in abiotic controls (*n* = 3 each).

In the presence of AFFF pre-sorbed solids, precursor sorption and biotransformation differed considerably between the anionic 6:2 FtTAoS and the zwitterionic AmPr-FHxSA. On Day 0, substantial fractions of 6:2 FtTAoS were detected in the aqueous phase (34.2 ± 10.0% in biotic and 41.3 ± 5.3% in abiotic samples), indicating desorption from the solids. The corresponding aqueous- and solid-phase quantities were 66 ± 21 and 120 ± 18 nmol F_org_/vial in biotic samples and 90 ± 21 and 129 ± 33 nmol F_org_/vial in abiotic controls, respectively (**Figure 2a, b**). Within 308 days, the total amount of 6:2 FtTAoS decreased by 97.6 ± 2.2% in biotic samples (**Figure 2a**), whereas no decrease was observed in the abiotic controls, confirming that the loss was due to microbial transformation (**Figure 2b**). Periodic monitoring further showed that aqueous 6:2 FtTAoS concentrations decreased consistently over time in biotic samples relative to abiotic controls, indicating rapid biotransformation (**Figure S5**).

**Figure 2.**
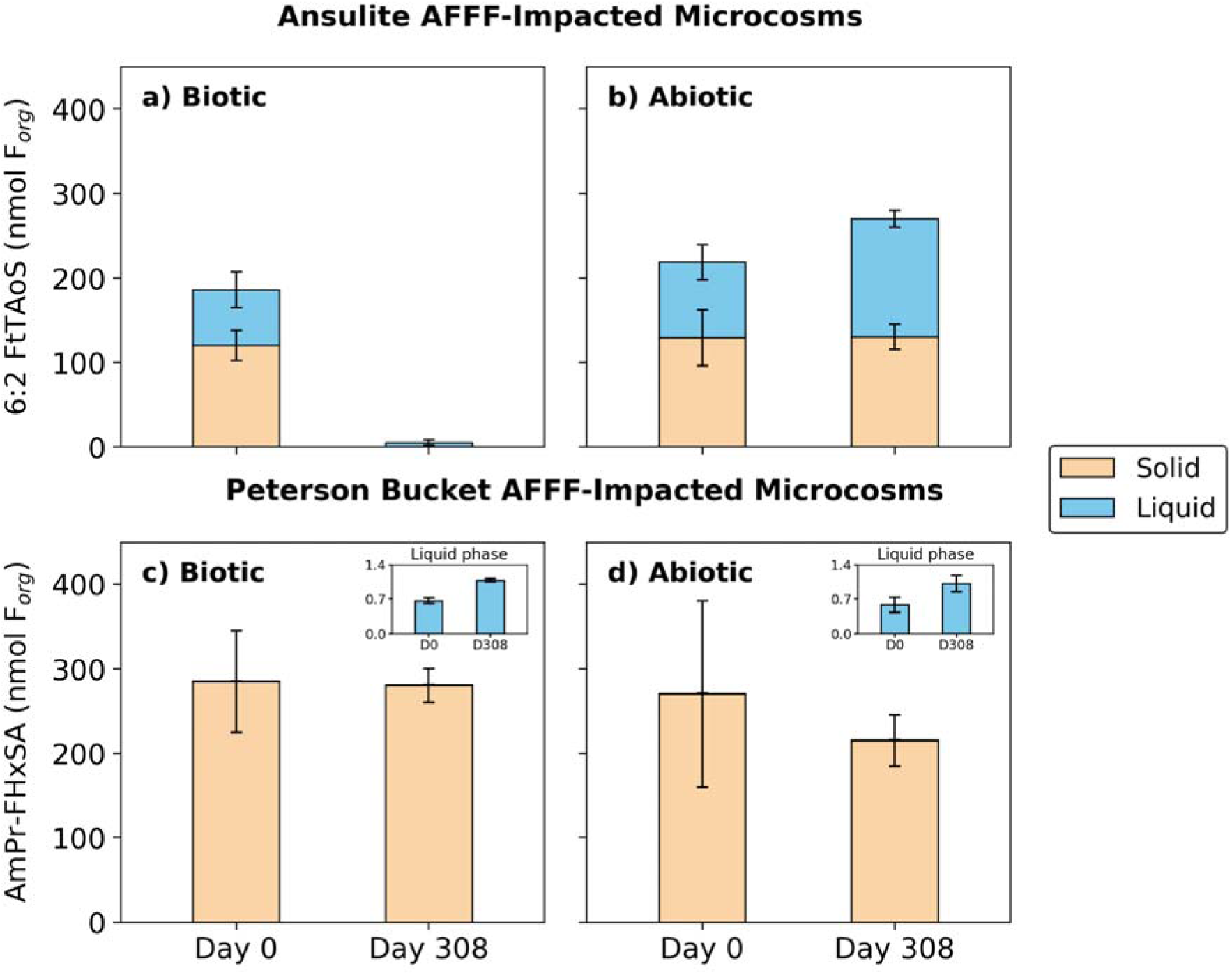
Phase distribution of 6:2 FtTAoS and AmPr-FHxSA in biotic and abiotic microcosms over 308 days. Mass distribution of 6:2 FtTAoS (top row; Ansulite AFFF-associated anionic precursor) and AmPr-FHxSA (bottom row; Peterson Bucket AFFF-associated zwitterionic precursor) during 308 days of incubation under biotic (a, c) and abiotic control (b, d) conditions. Stacked bars represent precursor amounts in the liquid phase (blue) and solid fraction (beige). The solid fraction includes precursors sorbed to both the solid mixtures and the container system (glass vial and rubber stopper). Error bars denote the standard deviation of triplicate microcosms (*n* = 3).

In contrast to 6:2 FtTAoS, AmPr-FHxSA remained almost entirely sorbed to the solid phase throughout the experiment. At Day 0, the aqueous phase contained 0.2 ± 0.1% of the total AmPr-FHxSA in the biotic samples and 0.3 ± 0.2% in the abiotic controls (**Figure 2c**, **d**). After 308 days, these fractions were 0.4 ± 0.1% and 0.5 ± 0.2%, respectively, with no apparent decrease in total AmPr-FHxSA mass (**Figure 2c**, **d**). These findings were consistent with continuous monitoring, which showed that the ratio of aqueous AmPr-FHxSA concentrations in biotic samples to those in abiotic controls remained generally close to unity (**Figure S5**).

The different headgroup charges of the two precursors likely contributed to their contrasting sorption behavior. At experimental pH values (6-7), 6:2 FtTAoS is predominantly anionic,^15,51,52^ whereas AmPr-FHxSA is expected to be mostly in the zwitterionic form, retaining a protonated tertiary amine.^20,27,31^ This positively charged amine moiety may favor interactions with negatively charged sites in the peat fraction (30%) of the synthetic solids, which were designed to promote sorption.^13^ Indeed, a previous study highlighted the importance of functional groups in governing the sorption affinity of zwitterionic PFAS including AmPr-FHxSA.^23^ In contrast, the anionic 6:2 FtTAoS desorbed from the solids, despite the presence of goethite (5%), which was added to enhance its sorption potential.

The two precursors also differed markedly in their extent of biotransformation. AmPr-FHxSA persisted despite being readily biotransformed in enrichment cultures without preloaded solids, suggesting that its persistence reflects sorption-limited bioavailability rather than intrinsic recalcitrance. Sorption-limited bioavailability has been reported for other ionizable contaminants, such as the cation paraquat.^38^ Similarly, nitrogen-containing PFAA precursors bearing a positively charged quaternary ammonium group showed strong sorption and negligible biotransformation, although the intrinsic recalcitrance of this functional group may also have contributed to their persistence.^46^ Taken together with the rapid biotransformation of the weakly sorbed 6:2 FtTAoS, these observations indicate that charge-dependent sorption lowered precursor bioavailability under our experimental conditions.

Despite near-complete biotransformation of 6:2 FtTAoS, phase-resolved concentrations alone cannot establish the phase in which transformation occurred. A plausible removal mechanism is sequential desorption followed by aqueous-phase biodegradation, as suggested for naphthalene in soils with low sorption capacity.^55^ Nonetheless, our data cannot exclude simultaneous solid-phase transformation. Approaches like compound-specific isotope analysis could help to further elucidate the phase in which transformation occurs, similar to its application for acetochlor and S-metolachlor in water-sediment systems.^56^

### Biotransformation of 6:2 FtTAoS to Oxidizable Products

Amongst the known 6:2 FtTAoS biotransformation intermediates,^15^ only 6:2 FtS was included in our target analyte list. This intermediate was already present on Day 0 and showed no statistically significant change over the 308-day incubation (*p* = 0.747; two-tailed Student’s *t*-test), although a small accumulation may have been masked by its high initial background concentration (**Figure S6)**. Targeted analysis also provided no evidence that 6:2 FtTAoS or other precursors present in Ansulite AFFF were biotransformed into terminal PFAAs. The total PFAA mass in both biotic and abiotic samples did not change significantly over time (*p* = 0.327 and 0.174, respectively; **Figure 3a, b**).

**Figure 3.**
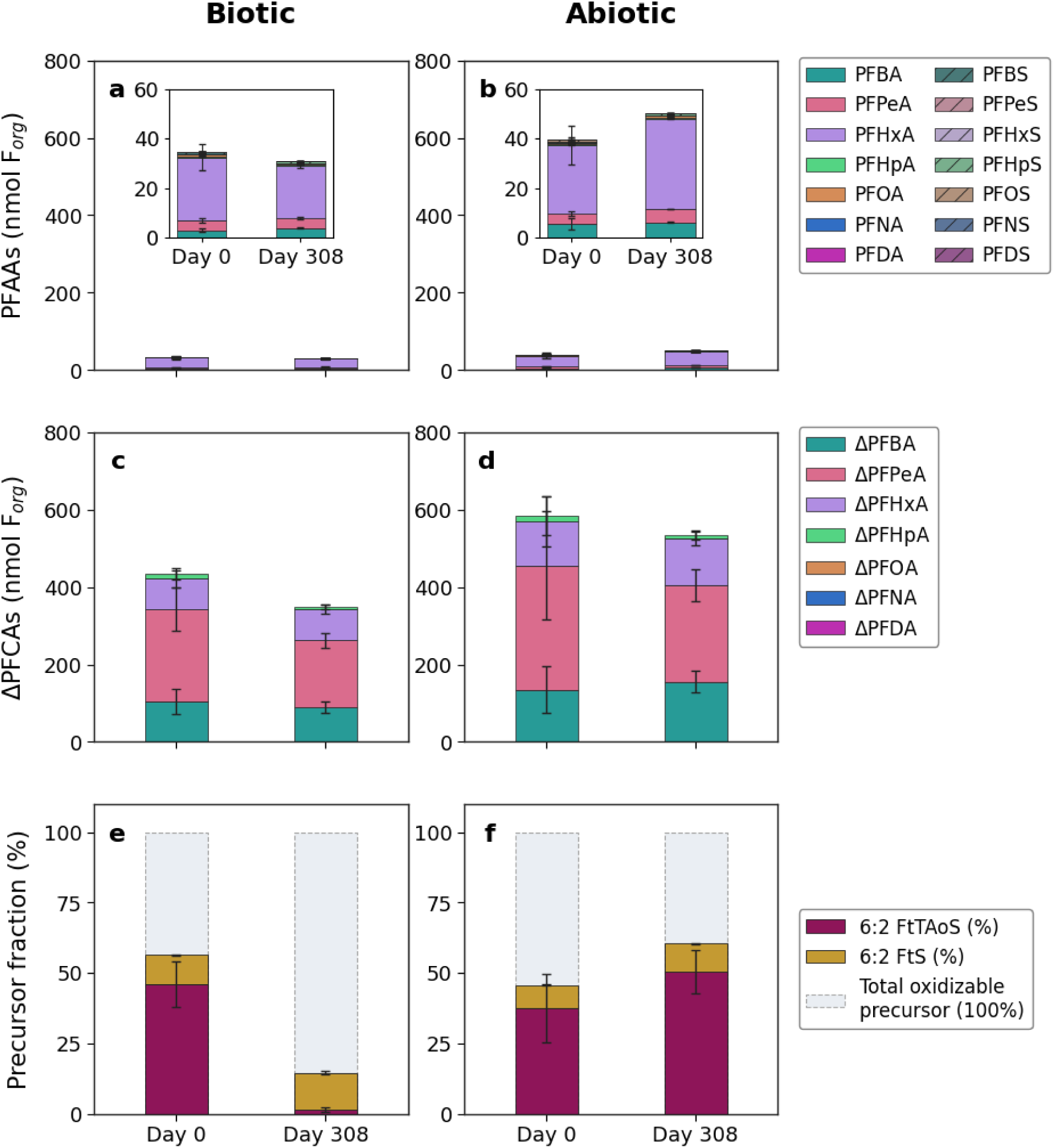
Biotransformation and chemical distribution of total PFAS (aqueous- and solid-phase combined) under biotic and abiotic conditions. (a, b) Concentrations of individual perfluoroalkyl acids (PFAAs) detected on Day 0 and Day 308 for (a) biotic and (b) abiotic treatments, with insets showing low-concentration components (0-60 nmol F_org_/vial). (c, d) Total oxidizable precursors (ΣΔPFCAs) on Day 0 and Day 308 for (c) biotic and (d) abiotic vials. (e, f) Relative proportion of 6:2 FtTAoS and 6:2 FtS precursor fraction (%) compared to total oxidizable precursor (100%) in (e) biotic and (f) abiotic setups on Day 0 and Day 308. Error bars represent mean values ± standard deviation (*n* = 3).

The TOP assay showed that the total oxidizable precursor pool remained unchanged under both biotic (*p* = 0.367; **Figure 3c**) and abiotic conditions (*p* = 0.804; **Figure 3d**). The stable mass of total oxidizable precursors in biotic samples, despite the decrease in 6:2 FtTAoS (**Figure 3e, f)**, suggests that 6:2 FtTAoS was transformed into products that remained in the oxidizable precursor fraction but were not detected by our LC-MS/MS method.

### Suspect Screening of 6:2 FtTAoS Transformation Products

To further characterize 6:2 FtTAoS biotransformation products, we screened aqueous samples from the Ansulite AFFF microcosms and from a reference enrichment for previously reported transformation products using HRMS (**Figures 4a, b**, **S7**, and **S8**).^15^ The reference enrichment was amended with pure 6:2 FtTAoS and contained no synthetic solids.

**Figure 4.**
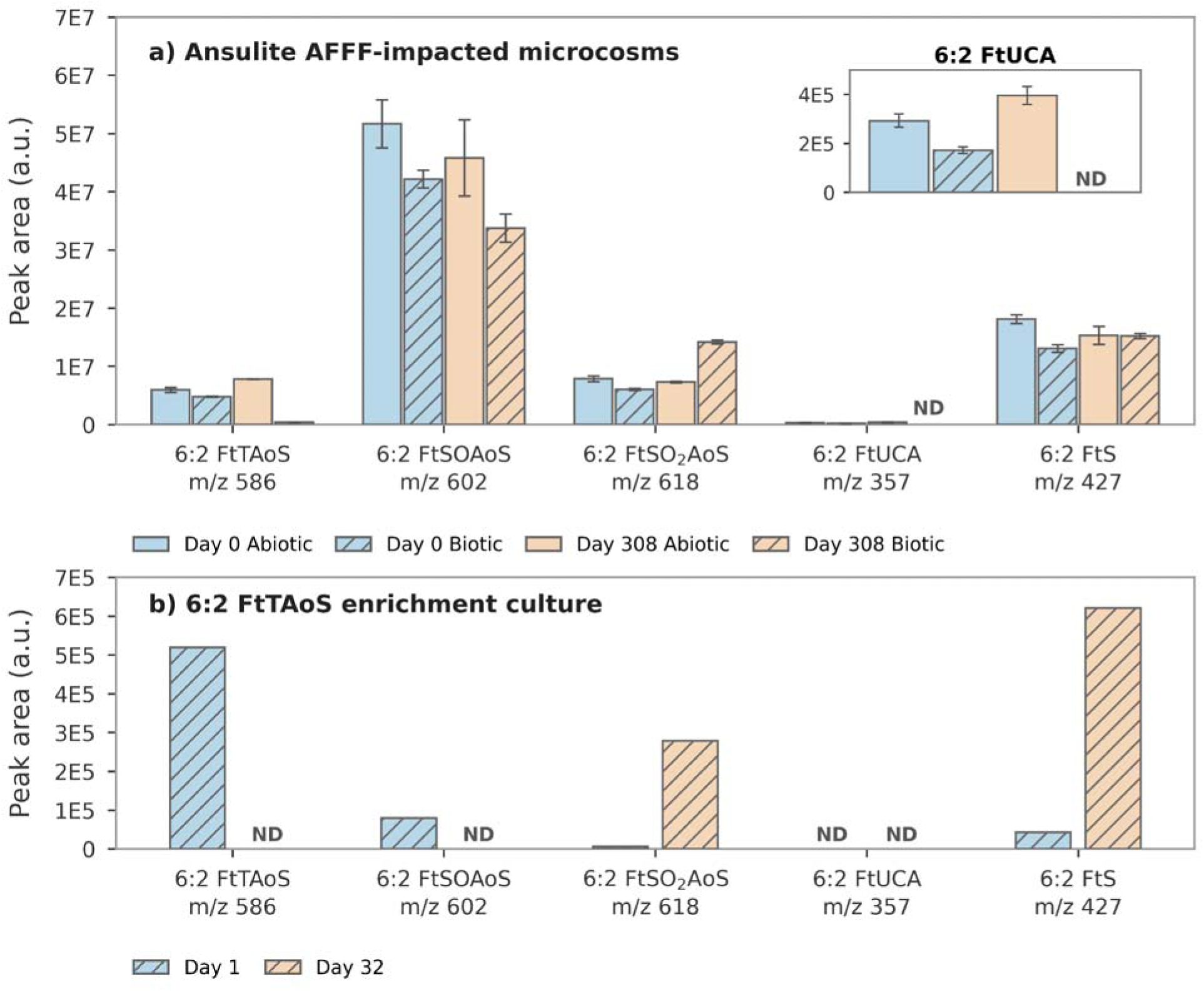
HRMS MS1 peak areas for tentative 6:2 FtTAoS transformation-product candidates in (a) Ansulite AFFF-impacted microcosms, sampled on Days 0 and 308 (mean ± standard deviation, *n* = 3 per time point), and (b) a separate enrichment experiment amended directly with pure 6:2 FtTAoS without added solids, sampled on Days 1 and 32 (*n* = 1 per time point). Peak areas permit comparisons only for the same compound within an experiment and are not concentrations. ND means no feature met the screening criteria, not a zero concentration. Data and spectra are provided in **Table S10** and **Figure S8**.

In the biotic samples of the Ansulite AFFF microcosms, the HRMS peak areas of 6:2 FtTAoS decreased by 92% over 308 days, consistent with the substantial decrease of total 6:2 FtTAoS mass measured by LC-MS/MS. Two features were tentatively annotated as 6:2 fluorotelomer sulfinyl amido sulfonate (6:2 FtSOAoS) and 6:2 fluorotelomer sulfonyl amido sulfonate (6:2 FtSO_2_AoS), corresponding to the previously reported sulfoxide and sulfone transformation products of 6:2 FtTAoS.^15^ Both annotations were assigned Level 3c confidence (**Text S7.3**), and both features also were detected on Day 0. Over 308 days, the 6:2 FtSOAoS signal decreased by 20% in biotic microcosms, whereas the 6:2 FtSO_2_AoS signal increased 2.3-fold in biotic microcosms but not in abiotic controls (**Figure 4a**). These changes are consistent with the previously proposed pathway involving sequential oxidation of the thioether group to a sulfoxide and then a sulfone intermediate.^15^

In the reference enrichment amended with pure 6:2 FtTAoS, the parent signal declined, while the signals of 6:2 FtSO_2_AoS and 6:2 FtS increased (**Figure 4b**), suggesting 6:2 FtTAoS as their parent compound. The increase in the 6:2 FtS signal contrasted with its limited net change in the solid-amended microcosms (**Figure 4a, Figure S6**).

The lack of 6:2 FtS accumulation in the solid-amended microcosms, despite parent compound depletion and an increased tentative 6:2 FtSO_2_AoS signal, may reflect limited downstream transformation of oxidized intermediates under these experimental conditions. Slow aerobic biotransformation of 6:2 FtS has previously been reported for diluted activated sludge, where microbial desulfonation was proposed to be a rate-limiting step.^57^ Furthermore, product formation from 6:2 FtTAoS can vary with growth conditions: Olivares *et al.* (2022) observed similar parent transformation rates but different PFCA yields when BTEX or DGBE was supplied as the primary carbon source.^58^ Differences in microbial function or co-substrate conditions could therefore contribute to the contrasting product patterns observed for the microcosm experiment and reference enrichment. Nonetheless, the high initial 6:2 FtS background concentration in the microcosms may also have contributed to the contrasting behavior observed in the two experiments. Importantly, the microcosms contained synthetic solids which were absent in the reference culture. Yet sorption-limited bioavailability is unlikely to explain the limited 6:2 FtS accumulation given that a substantial 6:2 FtS fraction was aqueous-phase associated (**Figure S6**).

Together, the targeted analyses, TOP assay, and suspect screening indicate that 6:2 FtTAoS biotransformation in the AFFF pre-sorbed microcosms produced oxidized intermediates rather than terminal PFAAs. This finding highlights that monitoring terminal PFAAs alone would underestimate precursor transformation and persistence at AFFF-impacted sites.

### AmPr-FHxSA Biotransformation

Despite the strong sorption of AmPr-FHxSA in Peterson Bucket-impacted microcosms, the signal for FHxSA, a key intermediate in its biotransformation pathway,^18^ increased approximately three-fold in biotic but not abiotic vials (**Figure 5a**, **b**). The absolute FHxSA increase however was minor (∼2 nmol F_org_ within 308 days), representing less than 1% of the initial AmPr-FHxSA mass, which aligns with the lack of apparent bulk AmPr-FHxSA decrease (**Figure 2c**). Despite the small molar increase, solid extract concentrations, which accounted for most of the total FHxSA, were within the LC-MS calibration range (0.2–10 µg L^-1^). Concentrations in raw extracts increased from 3.01 ± 0.20 µg L^-1^ (Day 0) to 9.88 ± 1.35 µg L^-1^ (Day 308), thus supporting the reliability of our FHxSA quantification. In contrast to this finding, FHxSA accumulation was greater in the enrichment culture without pre-loaded solids, reaching approximately 18% of the initial AmPr-FHxSA concentration after 83 days (**Figure S4**). Contributions from other C6 sulfonamide-based precursors in Peterson Bucket (e.g., TAmPr-FHxSA) to FHxSA formation cannot be excluded in either system though.

**Figure 5.**
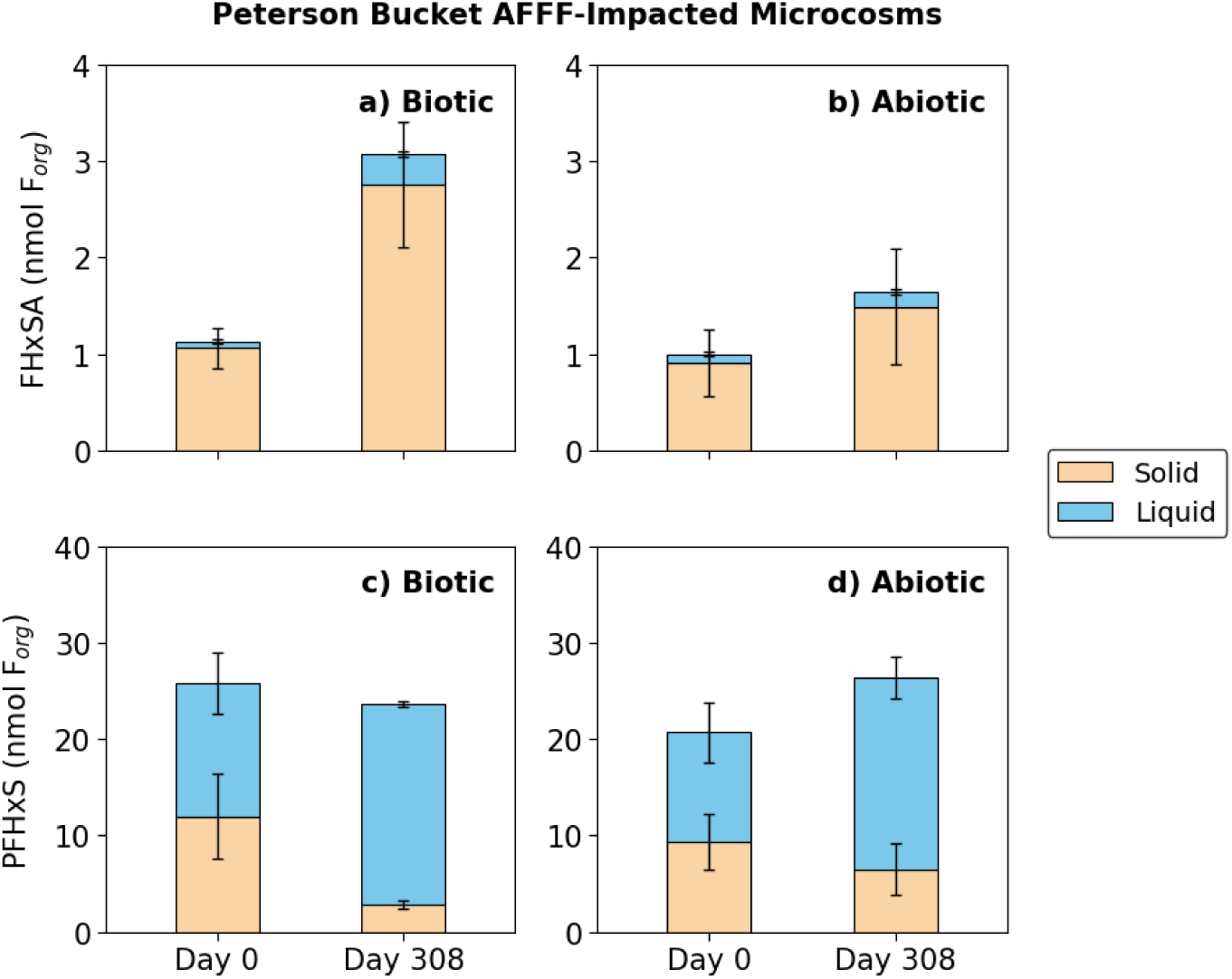
Partitioning of the intermediate FHxSA (biotic, a; abiotic, b) and the transformation product PFHxS (biotic, c; abiotic, d) during AmPr-FHxSA biotransformation in microcosms of Peterson Bucket AFFF-impacted solids. Error bars indicate standard deviations (*n* = 3).

In the microcosm experiments, the similarly limited extent of FHxSA formation (<1% of the initial AmPr-FHxSA mass) and AmPr-FHxSA desorption (<1% over 308 days) indicates rate-limited transformation of the desorbed AmPr-FHxSA fraction.^59,60^ Alternatively, slow transformation of sorbed AmPr-FHxSA could have occurred,^61,62^ although sorption of the protonated tertiary amine headgroup might have restricted microbial access to this moiety, which is involved in most initial oxidation steps.^18,54^

The terminal product PFHxS did not accumulate in either the microcosms or enrichment culture (**Figure 5c,d, Figure S4**). Although FHxSA can undergo further transformation to PFHxS, this process has been reported to be relatively slow,^54^ and the solid-phase association of FHxSA in the microcosms could have further limited its bioavailability.

In contrast to FHxSA, PFHxS was predominantly in the aqueous phase at the end of the experiment. Its aqueous fraction increased by approximately 30% (*p* < 0.05) in both biotic and abiotic vials over the incubation period (**Figure 5c**, **d**). The two compounds have the same perfluorinated chain length and differ only in the presence of a sulfonamide head for FHxSA compared to a sulfonate headgroup in PFHxS. Based on their chemical structures, the greater aqueous-phase preference of PFHxS over FHxSA is consistent with the reported lower sorption of sulfonates compared with sulfonamides.^23^

### Precursor Sorption Affinity in Relation to Bioavailability

To place the sorption behavior observed in our microcosm experiments and its implications for bioavailability in a broader environmental context, we determined and reviewed published data on *K*_d_ values across environmentally relevant solids and soil. For 6:2 FtTAoS, batch sorption experiments with synthetic solids of varying organic carbon (OC) and iron oxide contents yielded relatively low *K*_d_ values (0.19–5.25 L kg^-1^), despite slight increases with organic matter and iron minerals (**Figure 6a**, **Figure S9**). The *K*_d_ value determined for the abiotic Ansulite microcosm solids was slightly higher (9.22 ± 1.09 L kg^-1^, **Figure 6a**), consistent with its greater OC content (∼15%, **SI Text S2**), yet desorption and near-complete biotransformation were observed. Furthermore, these values fall within or slightly below literature-reported *K*_d_ values for structurally similar fluorotelomer sulfonate precursors (**Figure 6b**, **Text S9**).^34^

**Figure 6.**
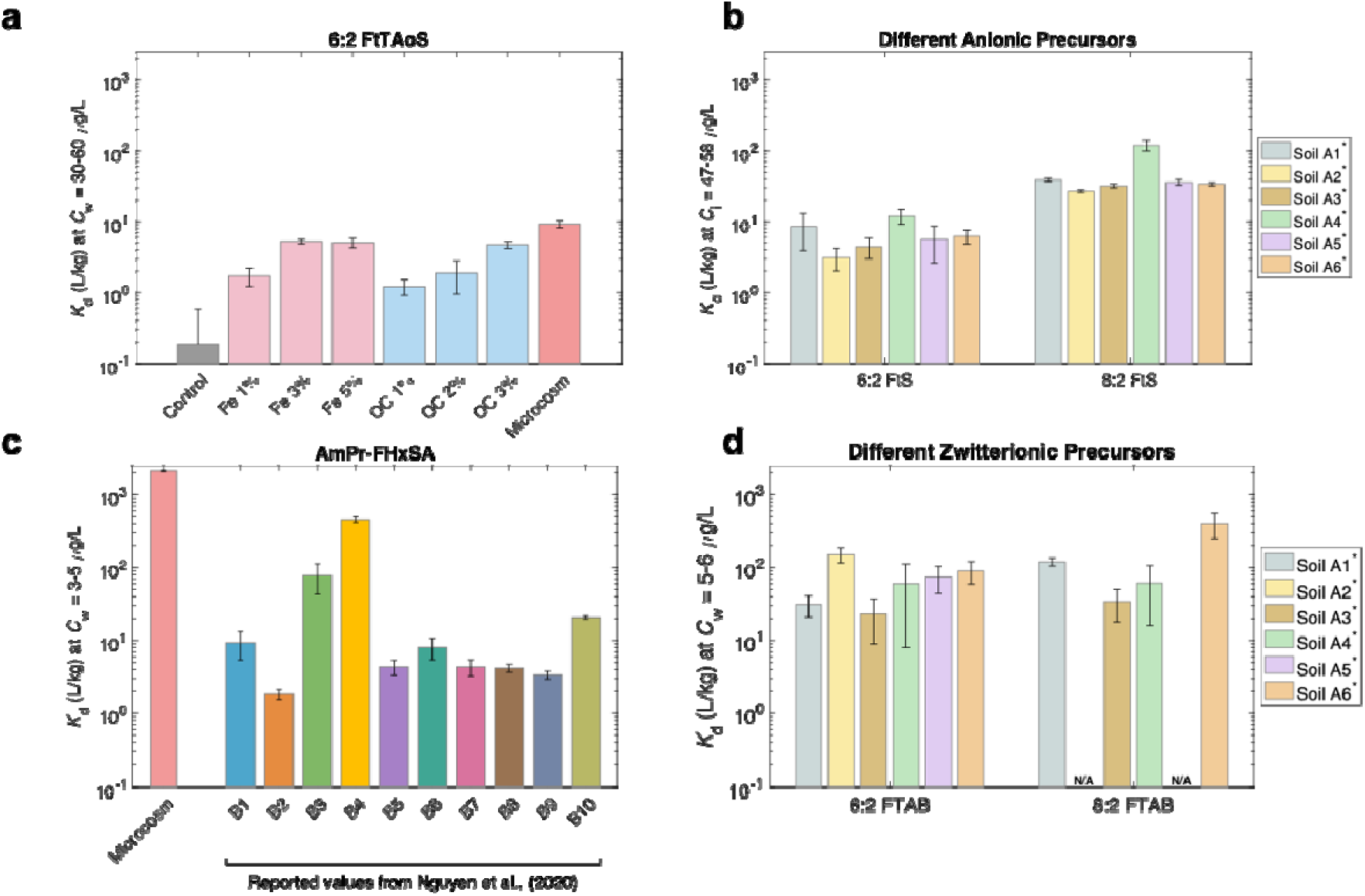
Distribution coefficients (*K*_d_) for anionic and zwitterionic PFAS for synthetic and natural solids. (a) Measured *K*_d_ values of 6:2 FtTAoS across sand (control), organic matter (OC 1-3%), iron (Fe 1-5%), and Day 308 abiotic microcosms (OC 15%, Fe 5%), calculated at comparable aqueous equilibrium concentrations (*C*_w_ = 30-60 μg/L). (b) Literature *K*_d_ values for 6:2 FtS and 8:2 FtS across six soils (loam, silt loam, and clay; OC 0.1–7.7%; marked with asterisks), adapted from Barzen-Hanson *et al.* (2017).^34^ (c) Measured *K*_d_ of AmPr-FHxSA in Day 308 abiotic microcosms at *C*_w_ of 3-5 μg/L compared to literature-reported *K*_d_ values at initial aqueous concentration (*C*_i_) of 5 μg/L.^23^ (d) Literature *K*_d_ values for 6:2 FTAB and 8:2 FTAB, adapted from Barzen-Hanson *et al.* (2017).^34^ *K*_d_ values were not reported for 8:2 FTAB in Soils A2 and A5. Soil properties (Soils A1-A6 and B1-B10) are provided in **Table S4**.

In contrast, AmPr-FHxSA exhibited a *K*_d_ value of 2100 ± 48 L kg^-1^ in the abiotic Peterson Bucket microcosms (**Figure 6c**). This value was more than 200-fold greater than the *K*_d_ determined for 6:2 FtTAoS in the abiotic Ansulite microcosms. Higher *K*_d_ values for zwitterionic precursors with net neutral charge or terminal positive functional groups compared to anionic PFAS of equivalent chain length are also consistent with reported trends (**Figure 6b**, **d**).^25,34^ However, the sorption affinity of zwitterionic precursors can vary substantially with soil properties and pH.^23^ For AmPr-FHxSA, a published study indicated *K*_d_ values ranging from 1.83 to at least 456 L kg^-1^ across ten soils at pH ∼7, at an initial spiking concentration of 5 µg L^-1^ (OC: 0.08–4.90 %, **Figure 6c**).^23^

The contrasting *K*_d_ values in relation to the extent of biotransformation observed for 6:2 FtTAoS and AmPr-FHxSA support the hypothesis that *K*_d_ may serve as a useful indicator of precursor bioavailability. Such an indicator would be particularly relevant for zwitterionic precursors, such as AmPr-FHxSA, for which condition-dependent sorption may influence bioavailability and, in turn, the potential for PFAA formation.

## ENVIRONMENTAL IMPLICATIONS

Precursors retained in AFFF-contaminated soils may serve as long-term PFAA sources, making the link between sorption and biotransformation critical for assessing the long-term fate of PFAS. We examined this relationship by investigating the biotransformation of two labile precursors that were sorbed onto synthetic solids prior to exposure to microbes. Under these conditions, the weakly sorbing 6:2 FtTAoS (anionic) underwent near-complete transformation, whereas strongly sorbing AmPr-FHxSA (zwitterionic) showed limited biotransformation and remained largely solid-associated (less than 1% in the aqueous phase after 308 days). Such strong retention may turn AmPr-FHxSA into a reservoir that could release PFAA and other mobile PFAS over decadal time periods. Strongly sorbed zwitterionic precursors also may be mobilized when environmental conditions such as ionic strength change, for example when floods or seawater intrusion take place. Enhanced AmPr-FHxSA release from organic-rich solids is much more likely to take place in the presence of saltwater than under freshwater conditions.^48^ Increased mobility could also increase precursor biotransformation. Additionally, the high variability in reported *K*_d_ values for zwitterions like AmPr-FHxSA across soil types further underscores the need for site-specific sorption assessment when evaluating environmental fate.^23,25^ Future studies should therefore investigate how changing environmental conditions as well as differences in solid properties influence the coupled sorption-biotransformation behavior of zwitterionic precursors to provide a basis for predictive tools for site-specific assessment of the risk of contaminant release from contaminated solids.

Our results further suggest that biotransformation does not necessarily proceed to terminal PFAAs under environmentally relevant conditions. Exposure to microbes can yield intermediates with different sorption affinities than their parent compounds or terminal products. For example, FHxSA was more strongly associated with the solid phase than the terminal product PFHxS and showed no further transformation under our experimental conditions. While this finding may reflect the reported slow transformation of FHxSA to PFHxS,^54^ its predominantly solid-phase association might additionally limit its bioavailability for subsequent transformation. These findings suggest that transformation intermediates and their phase partitioning should be taken into account when assessing the PFAA formation potential of individual precursors.

Finally, our study illustrates how charge-dependent sorption can influence precursor bioavailability and highlights the value of treating sorption as an important factor in microcosm biotransformation studies. While sorption controls in common microcosm experiments help distinguish sorptive losses from biotransformation, they do not necessarily establish how the extent of sorption influences precursor bioavailability and subsequent biotransformation. By deliberately selecting solid mixtures that promote precursor-specific sorption and quantifying sorption separately, we were able to assess the potential of solid-phase interactions to influence biotransformation. These insights inform efforts to evaluate biotransformation potential in light of precursor charge and sorption behavior.

## Supporting Information

The Supporting Information contains extended descriptions of the PFAS analytical workflow, including LC–MS/MS molecular and product ion scans, background information on PFCAs and PFSAs, definitions of abbreviations used throughout the manuscript, and ion characteristics of the AFFF formulations. A summary of all acronyms is provided in **Table S11**.

## Acknowledgement

The authors thank Professors Jennifer Field (Oregon State University) and Christopher Higgins (Colorado School of Mines) for providing neat AFFFs (Peterson Bucket and Ansulite).

