## Supporting Information for "Charge-Dependent Sorption Controls the Bioavailability and Biotransformation of PFAA Precursors in AFFF-Impacted Solids"

[1] Department of Civil and Environmental Engineering
University of California, Berkeley
Berkeley, CA 94720
United States

[2] Eawag: Swiss Federal Institute
of Aquatic Science and Technology,
Überlandstrasse 133, 8600 Dübendorf,
Switzerland

[3] Department of Civil and Environmental Engineering
University of Tennessee
Knoxville, TN 37996
United States

[4] Engineering and Sciences Practice
Secretariat
San Francisco, California 94105
United States

[5] School of Civil and Environmental Engineering
Cornell University
Ithaca, NY 14853
United States

[6] Department of Civil and Environmental Engineering
University of California, Irvine
Irvine, CA 92697
United States

[†]Equal first author contribution

***Correspondence:**
Lisa Alvarez-Cohen
lisaac@berkeley.edu


**Summary of Content: 28 Pages, 9 Texts, 9 Figures, 11 Tables**

#### Text S1. AFFFs used in the study.

Two structurally distinct AFFFs were used in this study: a fluorotelomer-based formulation (Ansulite) and an electrochemical fluorination (ECF)-based formulation referred to as the Peterson Bucket. Ansulite, manufactured by ANSUL and estimated to have been produced around 2008, contains relatively high concentrations of 6:2 FtTAoS.[1] The Peterson Bucket consists of a mixture of legacy 3M AFFF formulations manufactured during the 1980s and 1990s and is known to contain sulfonamide-based PFAS, including AmPr-FHxSA. The ionic compositions of the AFFFs are summarized in **Table S1**.

#### Text S2. Solid Loading and Elution Procedures.

Solid loading and elution procedures were adapted from previously established methods. [1] Briefly, Ottawa sand (Sigma Aldrich), Pahokee peat (International Humic Substances Society), and goethite (Sigma Aldrich) were homogenized at the ratios specified in the main text. Solid mixtures consisting of sand + peat and sand + peat + Fe were prepared and used to evaluate PFAS precursor sorption and desorption behavior (**Figure S1**). Details on peat characteristics are collected from Yoon *et al.*, 2025[1] and provided in **Table S3**. The resulting bulk organic carbon (OC) content in the final solids mixtures was approximately 15%, based on the measured OC content of Pahokee peat (~47%).

For AFFF loading, approximately 25 g of each solid mixture was equilibrated with 150-fold diluted AFFF solutions prepared in synthetic freshwater (pH 8) in methanol-rinsed polypropylene tubes under batch conditions. Samples were incubated on an orbital shaker (20 rpm) at room temperature for 7 days to achieve sorption equilibrium. Following equilibration, 10 g subsamples were air-dried and stored at -20 °C prior to PFAS extraction and quantification.

The remaining 15 g of AFFF-loaded solids were subjected to elution with 150 mL of synthetic freshwater (solid-to-liquid ratio of 1:10, w/w). Elution was conducted in glass columns under ambient conditions to evaluate the release of sorbed PFAS and precursor compounds. After elution, solids were air-dried and stored at -20 °C for no more than 2 weeks prior to extraction and analysis.

All experiments were conducted in triplicate. Synthetic freshwater was prepared using reagent-grade chemicals dissolved in ultrapure water. The solution contained $MgCl_2 \cdot 6H_2O$ (0.075 mM, Sigma-Aldrich, Reagent Plus ≥99%), $CaCl_2 \cdot 2H_2O$ (0.75 mM, Fisher Chemical, Certified ACS), $Na_2SO_4$ (0.33 mM, Spectrum Chemical, ACS reagent), $NaHCO_3$ (1.0 mM, Biobasics, ACS reagent), $NaNO_3$ (0.072 mM, Fisher Chemical, Laboratory grade), $NH_4Cl$ (0.072 mM, Thomas Scientific, ACS reagent), and $NaH_2PO_4 \cdot H_2O$ (0.016 mM, Fisher Chemical, Certified ACS). Additional details on solid characteristics collected from Barzen-Hanson *et al.*, 2017[2] are provided in **Table S4**.

#### Text S3. Enrichment Culture Preparation and Maintenance.

Wet sediment samples were collected from a depth of ~10 - 20 cm at a coastal saltmarsh in Emeryville, California (37.837468° N, 122.297492° W) and stored at 4 °C prior to use. Incubations were conducted in 160 mL methanol-rinsed glass vials fitted with butyl rubber stoppers. Primary enrichments were amended with $10^3$-fold diluted Ansulite or 100-fold diluted Peterson Bucket AFFF.

Pure oxygen gas was periodically injected into the vial headspace to maintain an oxygen concentration between 15-24% (v/v; **Figure S2**) by periodically amending bottles with pure oxygen using a 0.2 μm-filtered gastight syringe, followed by brief depressurization through a sterile needle inserted into the cap valve. Oxygen concentrations were determined by injecting 250 μL of microcosm headspace into a Hewlett-Packard 5890 GC equipped with a TCD and an Alltech HAYESEP Q column (80/100 mesh, 0.085″ ID × 6′), operated isothermally at 30 °C.

#### Text S4. ATP Monitoring.

To confirm microbial activity, ATP was quantified at 7–21 day intervals in all live and abiotic samples using a luminescence-based assay.[3] Briefly, a reagent was prepared by combining BacTiter-Glo™ Buffer with lyophilized BacTiter-Glo™ Substrate (Promega). For sample analysis, the reagent and diluted samples were preheated separately in a heating block at 38 °C for 3 minutes. Subsequently, 50 μL of reagent was mixed with 450 μL of sample, vortexed, and incubated at 38 °C for 20 seconds. The mixture was then transferred to a GloMax® 20/20 Single Tube Luminometer (Model E6080) and measured as integrated luminescence over 10 seconds in relative light units (RLU). ATP concentrations were calculated from a standard curve generated using a 10 mM rATP stock solution (Promega; Cat. No. P1132).

#### Text S5. PFAS Extraction and TOP Assay Procedures

The following methods were adapted from previously published procedures described by Yoon *et al.*, 2025.[1] Air-dried solids (0.5 g) were transferred into methanol-rinsed 15 mL polypropylene (PP) tubes and extracted twice with 4 mL of basic methanol (0.4 M $NH_4OH$ in MeOH) following vortexing, 15 min sonication, and centrifugation at 10,000×g for 10 min. Supernatants were collected into new PP tubes after each extraction cycle. Subsequently, two additional extraction cycles were conducted using 4 mL of acidic methanol (0.4 M HCl in MeOH), and all supernatants were combined. An additional 0.4 mL of 10 N NaOH was added prior to centrifugation. Extracts were purified using ENVI-CARB graphite cartridges (6 cc/500 mg; Sigma-Aldrich, St. Louis, MO, USA) and concentrated to 2 mL under a gentle nitrogen stream at 45 °C prior to TOP assay analysis.

The total oxidizable precursor (TOP) assay was employed to estimate oxidizable PFAS precursors that could not be directly quantified by target analysis due to the limited availability of analytical standards. Under alkaline persulfate oxidation conditions, oxidizable precursors are transformed into measurable perfluoroalkyl carboxylic acids (PFCAs), allowing indirect quantification of unidentified precursor species based on changes in PFCA concentrations before and after oxidation (ΔPFCAs). Liquid-phase PFAS were quantified in supernatants collected during loading steps and in effluents collected during elution experiments.

For Pre-TOP analysis, 0.2 mL aliquots of extract were mixed with 160 μL methanol and 40 μL of a 10× concentrated isotopically labeled internal standard mixture. The internal standard mixture contained 20 μg/L mass-labeled PFBS, PFPeA, PFHpA, 4:2 FtS, 6:2 FtS, 8:2 FtS, and MPFAC-MXA standards (Wellington Laboratories, Guelph, ON, Canada). The MPFAC-MXA mixture contained mass-labeled PFBA, PFHxA, PFOA, PFNA, PFDA, PFUnDA, PFDoDA, PFHxS, and PFOS.

For Post-TOP analysis, separate 0.2 mL aliquots were dried completely under nitrogen and reacted with 0.4 mL of oxidation solution containing 300 mM sodium persulfate in 875 mM

NaOH, followed by overnight incubation at 85 °C. Following oxidation, sample pH was adjusted to 5-8 using 10 N NaOH and HCl. Samples were then mixed with 0.4 mL methanol, centrifuged, and combined with LC-MS grade water and isotopically labeled internal standards prior to LC-MS/MS analysis.

Glass containers were rinsed with 3 mL of basic methanol (0.4 M $NH_4OH$) followed by the same volume of acidic methanol (0.4 M HCl) and pure methanol. All rinsates were combined and subjected to pre- and post-TOP assay analysis. PFAS recovered from container rinses were accounted for as part of the solid-sorbed fraction.

#### Text S6. Batch Sorption Sampling, Analytical Preparation, and Data Analysis.

##### Text S6.1. Sample Preparation and Extraction.

Batch reactors (0.3 g solid mixture, 3 mL synthetic freshwater, pH 8) were placed on a horizontal shaker at 60 rpm at room temperature (22±2°C). Reactors were sampled at 6-7 time points over 0-120 h to confirm equilibration. At each sampling point, 0.2 mL of the aqueous supernatant was withdrawn. To quench and extract, the 0.2 mL aliquot was immediately mixed with 0.2 mL methanol and centrifuged at 20,000×g for 10 min. A 0.2 mL volume of the resulting supernatant was transferred and combined with 0.04 mL of isotopically labeled internal standard (10× concentration) and 0.16 mL LC-MS grade water prior to LC-MS/MS analysis.

##### Text S6.2. Determination of Distribution Coefficients ($K_d$).

Distribution coefficients ($K_d$) were calculated using equilibrium aqueous ($C_w$) and solid-phase ($C_s$) concentrations according to:

$$K_d = C_s / C_w$$

where $C_w$ (µg/L) represents the measured aqueous concentration at equilibrium and $C_s$ (µg/kg) represents the corresponding sorbed concentration, calculated by mass balance. In addition to point-specific $K_d$ values, apparent $K_d$ values were also derived from the slope of linear regressions of $C_s$ versus $C_w$, using the concentration range where the majority of $C_w$ observations occurred.

To further evaluate partitioning behavior under long-term conditions, $K_d$ values were also estimated from abiotic microcosm vials collected at day 308. These vials were assumed to have reached equilibrium due to the extended incubation period, and biotransformation was considered negligible under abiotic conditions employed in this study, which included the addition of 30 mM sodium azide. Therefore, observed distributions between aqueous and solid phases were attributed solely to sorption-desorption processes, allowing independent estimation of $K_d$ under microcosm conditions. However, because sodium azide inhibits microbial respiration and potentially influences sorption behavior or redox-sensitive processes, $K_d$ values under fully untreated abiotic conditions may differ, and further investigation is warranted beyond the scope of this study.

##### Text S6.3. Freundlich Sorption Isotherm.

To characterize nonlinear sorption behavior, Freundlich isotherm parameters were determined using the relationship:

$$C_s = K_f \, C_w^{\,n}$$

Linear regression was performed on log-transformed data (log $C_s$ vs. log $C_w$) to obtain the Freundlich exponent ($n$) and coefficient ($K_f$). The goodness of fit was evaluated using the coefficient of determination ($R^2$).

Freundlich parameters ($K_f$ and $n$) were used to describe overall sorption behavior and assess nonlinearity, while $K_d$ values evaluated at equilibrium aqueous concentrations were used to facilitate comparison with literature within similar concentration ranges. Because $K_d$ values are inherently concentration-dependent under nonlinear sorption conditions, comparisons were made at comparable equilibrium aqueous concentrations.

#### Text S7. HRMS Suspect Screening Workflow, Compound Identification, and Data Interpretation.

##### Text S7.1. HRMS Sample Preparation and Experimental Controls.

HRMS screening focused on Ansulite-amended microcosms because substantial 6:2 FtTAoS depletion occurred without corresponding terminal PFAA formation, whereas AmPr-FHxSA showed negligible parent depletion in Peterson Bucket-amended microcosms.

Aqueous samples were collected at Day 0 and Day 308 from both biotic and abiotic microcosm incubations with Ansulite AFFF. Four treatment groups were evaluated in triplicate: Day 0 biotic, Day 0 abiotic, Day 308 biotic, and Day 308 abiotic ($n = 3$ per group). Two procedural blanks were carried through the full solid-phase extraction (SPE) and analytical workflow to monitor background PFAS contamination associated with sample preparation.

In addition, single samples at each timepoint from a parallel enrichment subculture incubated with a pure 6:2 FtTAoS-spiked amendment (solid-to-liquid ratio < 0.01 w/v) were collected at Day 1 and Day 32 and analyzed alongside microcosm samples. These samples provided a qualitative positive-control comparison for 6:2 FtTAoS transformation in the absence of added solids. Because each timepoint was represented by a single measurement and the matrix differed from the AFFF microcosms, this comparison does not isolate the effect of solids.[4]

##### Text S7.2. LC-HRMS Analytical Parameters and Workflow

Suspect screening analyses were performed on aqueous extracts collected at Day 0 and Day 308 from Ansulite-amended microcosms (biotic and abiotic, $n = 3$), as well as single samples at each timepoint from pure 6:2 FtTAoS enrichment cultures at Day 1 and Day 32 (**Text S7.1**). Chromatographic separation was achieved on a Restek Ultra C18 column (150 × 2.1 mm, 3 µm; catalog no. 9174362) maintained at 30 °C, with a flow rate of 0.200 mL/min and a 10 µL injection volume. The aqueous mobile phase was water containing 5 mM ammonium acetate, and the organic mobile phase was methanol containing 5 mM ammonium acetate. The gradient was maintained at 1% organic mobile phase from 0 to 2 min, increased to 99% at 15 min, held at 99% through 19 min, returned to 1% at 20 min, and held at 1% through 40 min.

High-resolution mass spectral data were acquired in negative electrospray ionization (ESI−) mode using full-scan MS1 and data-dependent tandem MS/MS (MS2) acquisition; instrument settings are summarized in **Table S8**. Data processing was performed using Xcalibur version 2.0.7 (Thermo Fisher Scientific).

A targeted suspect list was constructed based on established aerobic biotransformation pathways for 6:2 fluorotelomer thioether amido sulfonate (6:2 FtTAoS), encompassing n:2 FtTAoS homologues, oxygenated intermediates (sulfoxide, 6:2 FtSOAoS; sulfone, 6:2 $FtSO_2AoS$), fluorotelomer sulfonate (6:2 FtS), unsaturated/saturated fluorotelomer carboxylic acids (6:2 FtUCA/6:2 FtCA), and terminal perfluoroalkyl carboxylic acids ($C_4$-$C_8$ PFCAs).

#### Text S7.3. Identification of Confidence Levels.

Identification confidence for detected PFAS features was assigned according to the standardized scheme established by Charbonnet *et al.* (2022),[5] where 6:2 FtTAoS, 4:2, 6:2 and 8:2 FtS, and the PFCAs and PFSAs were identified and quantified against authentic standards by targeted LC-MS/MS (Level 1a). In the HRMS data, 6:2 FtTAoS was detected at −2.2 ppm, and its change between Day 0 and Day 308 agreed with the LC-MS/MS measurements (a 92% vs 95% decrease in aqueous phase of biotic microcosms), confirming that the HRMS peak used in **Figure 4** corresponds to the quantified compound. The *n*:2 FtS ($n$ = 4, 6, 8) were present from Day 0 in both biotic and abiotic microcosms, consistent with AFFF constituents rather than transformation products. They formed a homologous series with a constant $CF_2$ Kendrick mass defect (−0.002) and retention times increasing with chain length (17.61, 19.41, and 20.58 min), and each showed a one-sulfur isotope pattern and loss of HF in MS2. 6:2 FtTAoS also served as the reference compound for evaluating HRMS fragmentation and isotope patterns. Its MS/MS spectrum showed a base peak at *m/z* 206, and its M+1 and $^{34}S$ isotope ratios were approximately 15% below theoretical values. That bias defined the tolerance applied to the other compounds.

The remaining candidates were evaluated on accurate mass, isotope pattern, MS2 fragments, and homologue evidence (**Table S9**; **Figures S7, S8**). Mass errors were −1.4 to −2.5 ppm. At the resolving power used (60,000), the $^{34}S$ isotopologue is resolved from $^{13}C_2$ and therefore indicates the number of sulfur atoms. 6:2 FtSOAoS and 6:2 $FtSO_2AoS$ gave $^{34}S$ ratios of 8.3% and 7.6%, consistent with two sulfur atoms (8.9% theoretical), whereas 6:2 FtS gave 4.1% (4.5% theoretical for one). MS2 spectra pooled from all scans of each compound gave fragments from the head group of 6:2 FtTAoS. The sulfoxides gave *m/z* 256, a sulfenic-acid fragment specific to the sulfoxide, together with *m/z* 206, and the sulfones gave *m/z* 206, the base peak of 6:2 FtTAoS. Kendrick mass defect (KMD) analysis on a $CF_2$ base showed that 4:2, 6:2, and 8:2 FtSOAoS share a Kendrick mass defect (−0.079) and the same MS2 fragments, with retention times increasing with chain length (17.94, 19.46, and 20.57 min). Their detection is consistent with the mixture of fluorotelomer chain lengths present in previously identified AFFF. Similarly, 6:2 and 8:2 $FtSO_2AoS$ formed a corresponding pair (19.66 and 20.67 min) (**Figure S7**). Only even-chain homologues were detected, consistent with fluorotelomer-based AFFF.

The tentative annotations of 6:2 FtSOAoS and 6:2 $FtSO_2AoS$ were supported by their previously reported formation from 6:2 FtTAoS and by headgroup fragments consistent with the parent compound, which was confirmed by targeted LC–MS/MS using an authentic standard. Related fragmentation patterns, $C_2F_4$ mass spacing, and retention times increasing with chain length further supported the assignments of 4:2 and 8:2 FtSOAoS and 8:2 $FtSO_2AoS$. These candidates were assigned Level 3c confidence (“circumstantial candidates by fragmentation evidence”). The available MS2 spectra did not provide the three or more diagnostic fragments required for Level 2b confidence. MS2 spectra were acquired in the linear ion trap at nominal mass, with limited fragment coverage above its low-mass cutoff. For the less abundant 8:2 homologues, isotope patterns were used as supporting rather than decisive evidence. The 6:2 FtUCA candidate (mass error: −1.8 ppm) was also assigned Level 3c confidence based on its consistency with the reported 6:2 FtTAoS transformation pathway and a fragment at *m/z* 293, acquired on the main chromatographic peak and tentatively assigned as $[M-H-CO_2-HF]^-$. A signal at the expected *m/z* of 4:2 $FtSO_2AoS$ was below the detection threshold and was excluded from the reported candidates. No library spectra or authentic standards were available for these Level 3c candidates; their structural annotations and fragment assignments remain tentative.

#### Text S7.4. Relative Peak Area Comparisons and Limitations.

Because isotopically labeled internal standards were unavailable for unmonitored transformation products, MS1 peak areas were used as relative signal intensities rather than calibrated concentrations. Due to substantial variations in ESI− ionization efficiency across different PFAS headgroups (e.g., amphoteric betaines vs. sulfonates vs. carboxylic acids), peak area comparisons between different compounds are strictly qualitative. Within-compound comparisons describe relative signal changes; differences in extraction recovery, matrix effects, and instrument response may also affect these changes. They do not establish concentration changes or transformation yields without appropriate calibration and quality controls.[6–8] Dilution-adjusted peak areas are summarized in **Table S10** (mean ± SD for triplicate microcosms; single measurements for the enrichment culture).

#### Text S7.5. Initial Background and Interpretation Limits.

Signals assigned to 6:2 FtSOAoS ($m/z$ 602), 6:2 $FtSO_2AoS$ ($m/z$ 618), and 6:2 FtS ($m/z$ 427) were already present at Day 0 in biotic and abiotic microcosms. Their presence at Day 0 does not distinguish original formulation constituents from products formed during storage or sample preparation. Peak areas for different compounds were not summed to estimate mass balance because compound-specific response factors and extraction recoveries were not established. Similar summed signals cannot establish interconversion or conservation of mass. PFCA concentration trends were evaluated using targeted LC-MS/MS rather than HRMS peak areas. Initial background and measurement variability limit attribution of small changes to new formation.

**Text S8. Sorption Mechanisms Driven by Iron Minerals and Organic Matter.** The sorption of 6:2 FtTAoS exhibited distinct dependencies on solid-phase composition, particularly between iron-amended and organic matter-amended systems. Freundlich parameters indicated strong nonlinearity in the control ($n = 0.35$, $R^2 = 0.23$), although the relatively poor model fit limits interpretation of sorption behavior in this system (**Figure S9**). In contrast, Fe-amended systems exhibited substantially enhanced sorption capacity, with $K_f$ values increasing from 4.89 (Fe 1%) to 72.57 (Fe 5%). These systems also showed nonlinear sorption behavior ($n$ = 0.35-0.92), with consistently high model fits ($R^2$ = 0.94-0.96), suggesting increasingly non-ideal sorption behavior in the presence of Fe minerals. The lower $n$ values observed at higher Fe content (e.g., $n = 0.35$ at Fe 5%) may be consistent with increasing surface heterogeneity or changes in sorption site accessibility, although Freundlich parameters alone cannot identify specific sorption mechanisms.

In contrast, OM-amended systems exhibited comparatively lower $K_f$ values (0.81-3.22) and near-linear sorption behavior ($n$ = ~1), with excellent model fits ($R^2$ = 0.92-0.99). These trends are consistent with relatively more homogeneous partitioning behavior in OM-containing systems, although additional mechanistic investigation would be needed to distinguish partitioning from specific adsorption processes. The relatively modest increase in $K_f$ with increasing OM content suggests that OM contributes to sorption primarily through partitioning mechanisms rather than strong site-specific interactions.

Overall, these results demonstrate that iron minerals strongly enhance sorption capacity and promote nonlinear, site-limited interactions, whereas organic matter leads to more linear and homogeneous partitioning behavior. This divergence in sorption behavior has important implications for predicting PFAS precursor mobility in subsurface environments with varying mineral and organic compositions.

**Text S9. Comparison with Literature-Reported Sorption Behavior of Structurally Similar PFAS Precursors.** Reported $K_d$ values for 6:2 FtS range from 3.1 to 12 L/kg, while those for 8:2 FtS span a wider and higher range of 27 to 120 L/kg. The $K_d$ values obtained for 6:2 FtTAoS (0.19-9.22 L/kg) fall within or slightly below the range reported for 6:2 FtS, indicating that the measured sorption behavior is environmentally realistic and consistent with compounds of similar fluorinated chain length. The similarity in $K_d$ between 6:2 FtTAoS and 6:2 FtS suggests that precursors with comparable chain lengths and sorption affinities may exhibit similar mobility and bioavailability, and thus potentially comparable biotransformation behavior under environmental conditions. In contrast, the substantially higher $K_d$ values reported for 8:2 FtS indicate much stronger sorption and reduced mobility, which may limit desorption and subsequent transformation. These differences highlight the importance of chain length and hydrophobicity in controlling precursor fate and suggest that while 6:2 FtTAoS-like compounds are likely to remain bioavailable, longer-chain precursors such as 8:2 FtS may behave differently and warrant further investigation.

Strong sorption of AmPr-FHxSA is consistent with the literature, where a representative soil sample from Barzen-Hanson *et al.* (2017) reported a $K_d$ of 840 ± 2.7 L/kg for a structurally similar precursor.[2] The agreement in magnitude between microcosm and literature values supports the environmental relevance of the observed sorption behavior.

Further context is provided by literature-reported $K_d$ values for related precursors, where 6:2 FTAB exhibited $K_d$ values ranging from 23 to 90 L/kg, and 8:2 FTAB ranged from 34 to 400 L/kg across different soils (**Figure 6d**). Notably, this trend is also qualitatively consistent with recent findings,[9,10] which reported greater retention of AmPr-FHxSA relative to 6:2 FTAB, further supporting the strong sorption affinity of this compound across different solids matrices. These $K_d$ values of zwitterionic species, while variable depending on soil properties, are consistently higher than those observed for anionic precursors, reinforcing the importance of molecular structure and charge in controlling sorption. The significantly elevated $K_d$ values for AmPr-FHxSA relative to 6:2 FtTAoS suggest that differences in sorption behavior may be influenced by multiple factors, including head group electrostatic interactions and perfluoroalkyl chain hydrophobicity. Additional details on solid characteristics collected from Barzen-Hanson *et al.*, 2017[2] are provided in **Table S4**.

### Supporting Figures

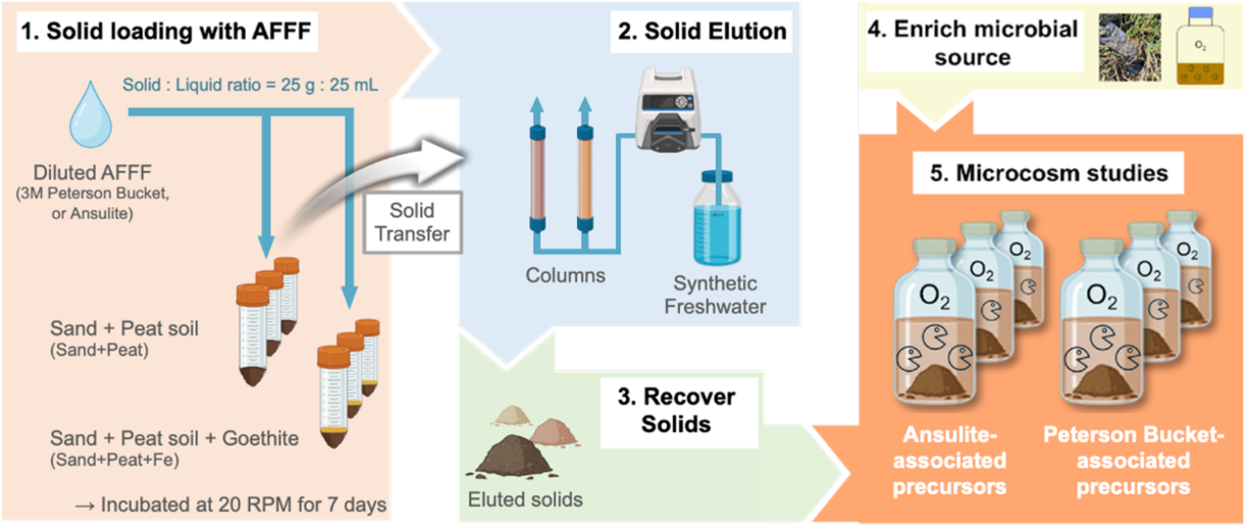



**Figure S1.** Schematic diagram of AFFF loading onto solids, followed by elution with synthetic freshwater and subsequent incubation with pre-grown microbial enrichment.

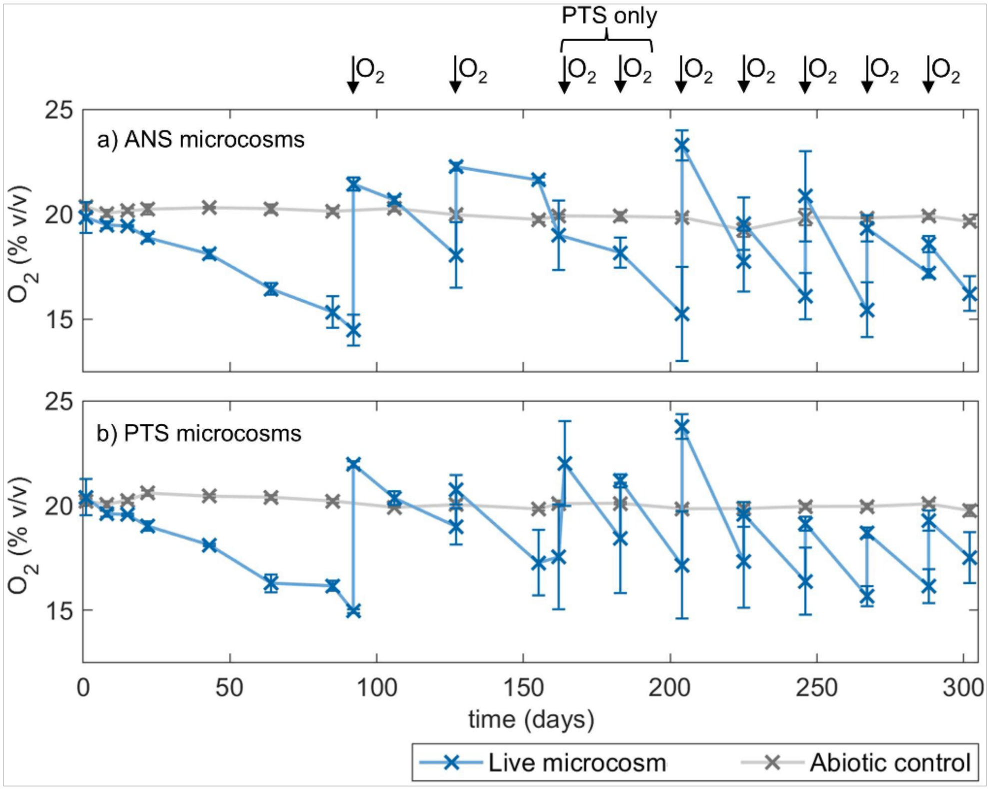



**Figure S2.** Oxygen ($O_2$, % v/v) consumption and replenishment in microcosm experiments conducted with Ansulite (ANS) AFFF (a) and Peterson Bucket (PTS) AFFF (b). Values represent means of three replicates. Error bars indicate standard deviation.

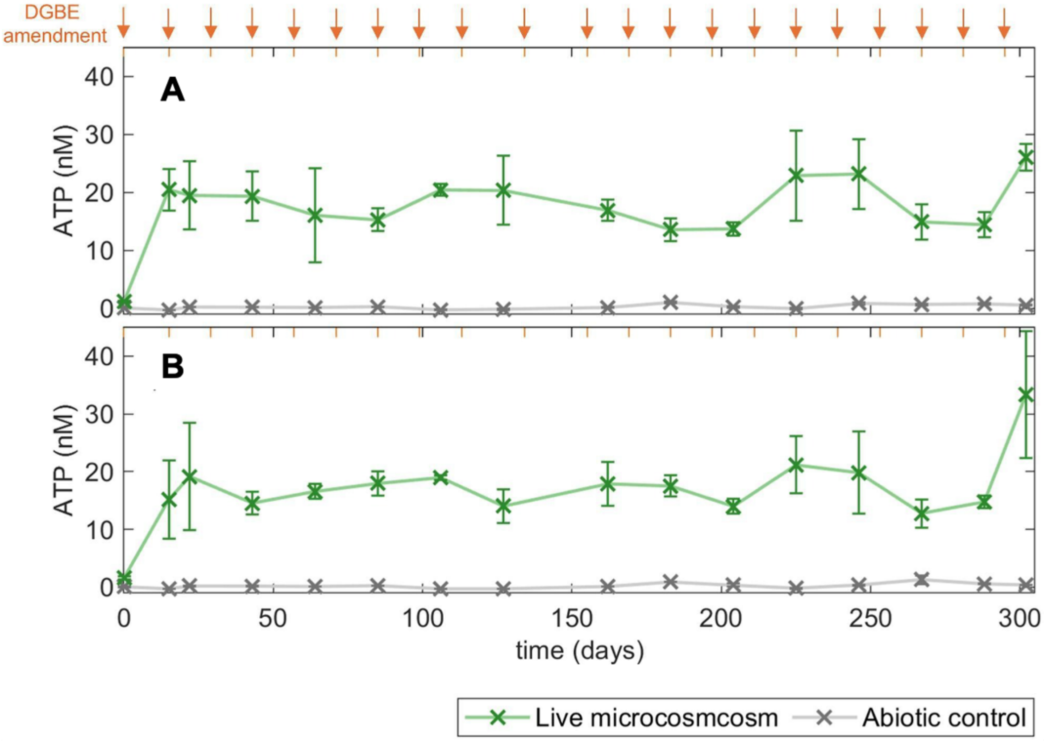


**Figure S3.** ATP measurements and DGBE amendments (orange arrows) for microcosm experiments conducted with Ansulite AFFF (A) and Peterson Bucket AFFF (B). DGBE starting concentrations (on day 0) and each subsequent amendment provided 20 mg/L DGBE.

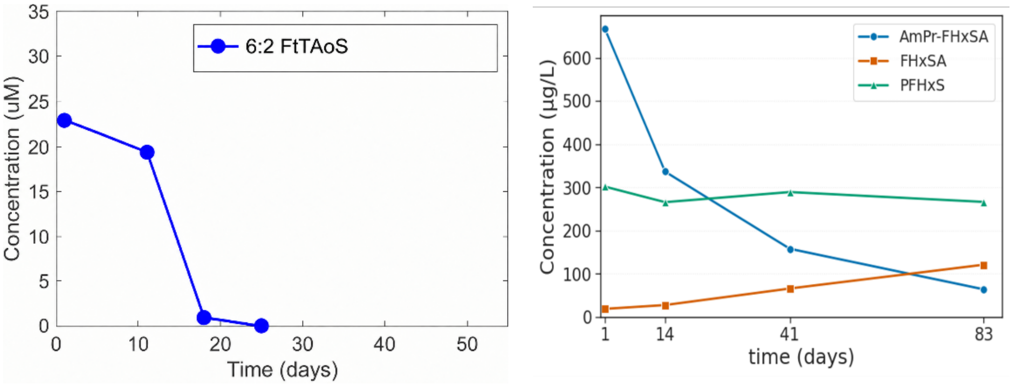


**Figure S4.** Biotransformation of 6:2 FtTAoS (left) and AmPr-FHxSA (right) in enrichment cultures without pre-sorption to solids. Concentration trends display the transformation of parent AmPr-FHxSA to the transformation intermediate FHxSA with no increase of the terminal product PFHxS.[11]

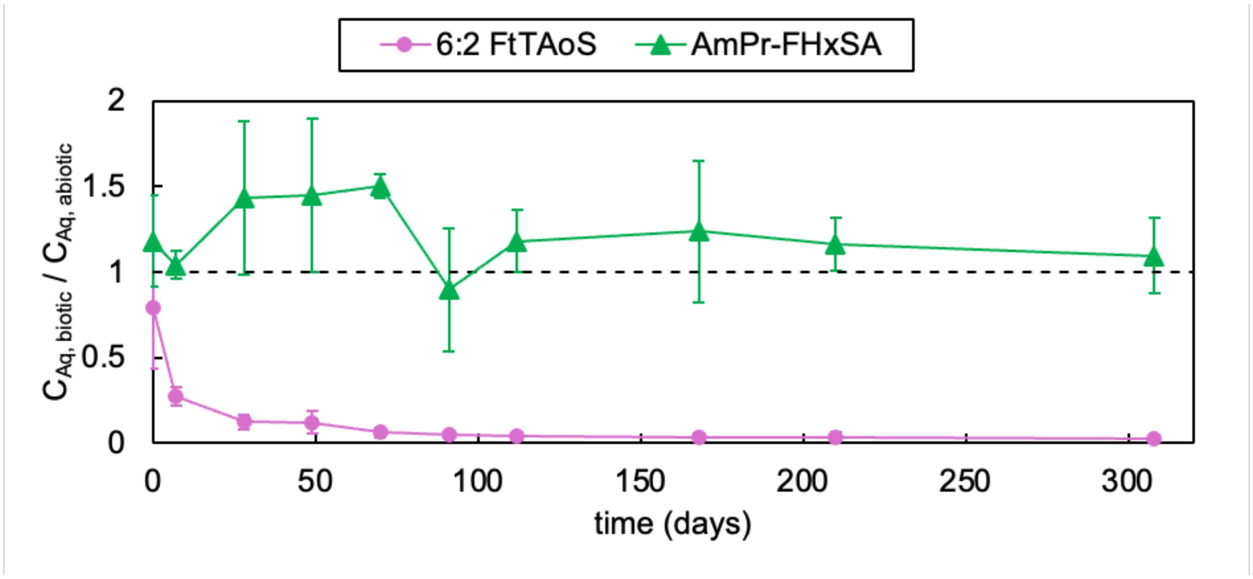


**Figure S5.** Continuous data for aqueous-phase concentration ratios of 6:2 FtTAoS (pink circle) and AmPr-FHxSA (green triangle) in biotic and abiotic vials over 308 days, collected from the continuous-vial set and sacrificial-vial set. The black dashed line represents a biotic-to-abiotic aqueous-phase concentration ratio of 1.

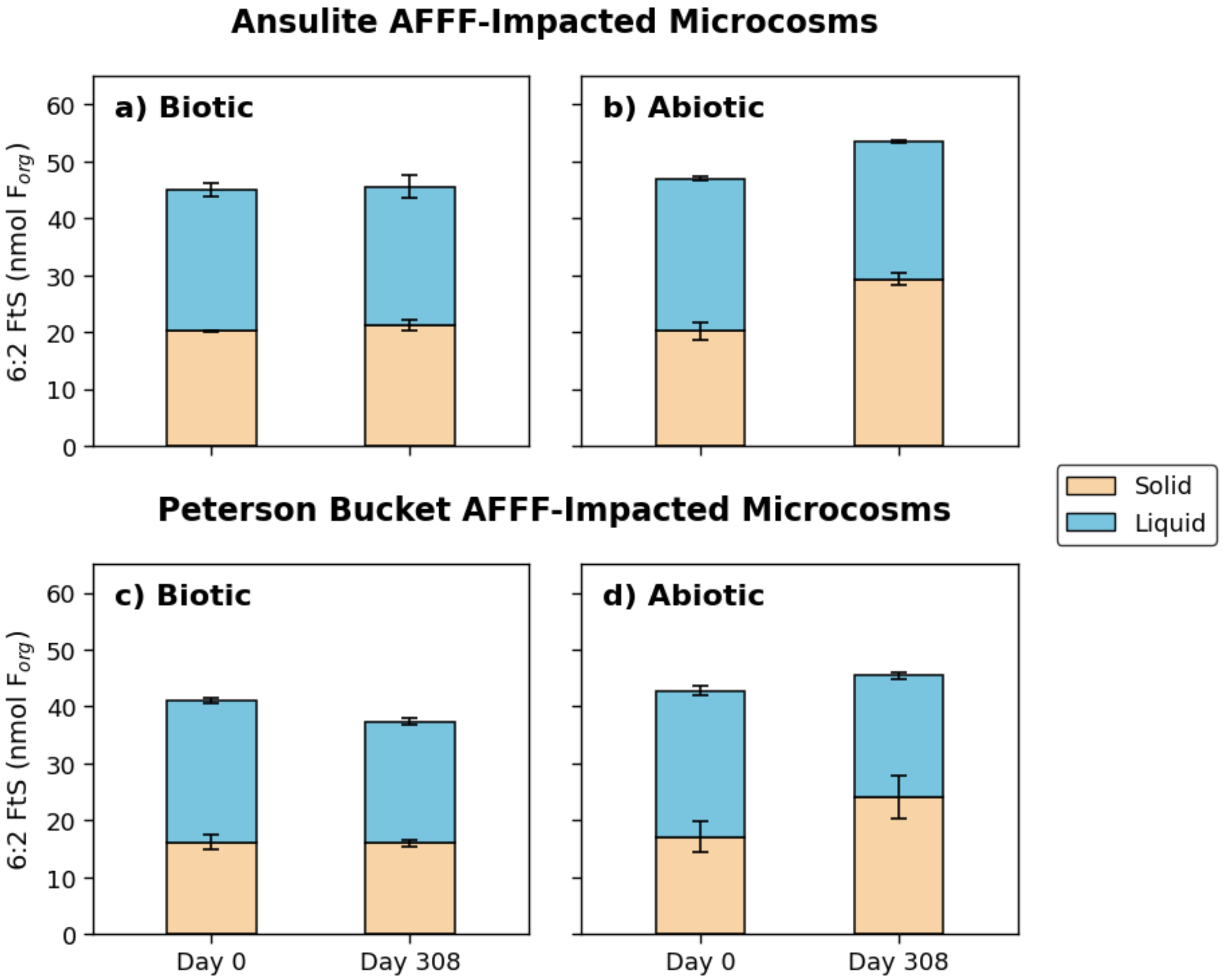


**Figure S6.** Phase distribution of 6:2 FtS in biotic and abiotic microcosms over 308 days. Mass distribution of 6:2 FtS (top row, Ansulite AFFF-associated experiments; bottom row, Peterson Bucket AFFF-associated experiments) during 308 days of incubation under biotic (a, c) and abiotic control (b, d) conditions. Stacked bars represent precursor amounts in the liquid phase (blue) and solid fraction (beige). The solid fraction includes precursors sorbed to both the solid mixtures and the container system (glass vial and rubber stopper). Error bars denote the standard deviation of triplicate microcosms ($n = 3$). 6:2 FtS detected in all microcosms are likely due to the carryover from the enrichments that were established with 6:2 FtTAoS spikes.

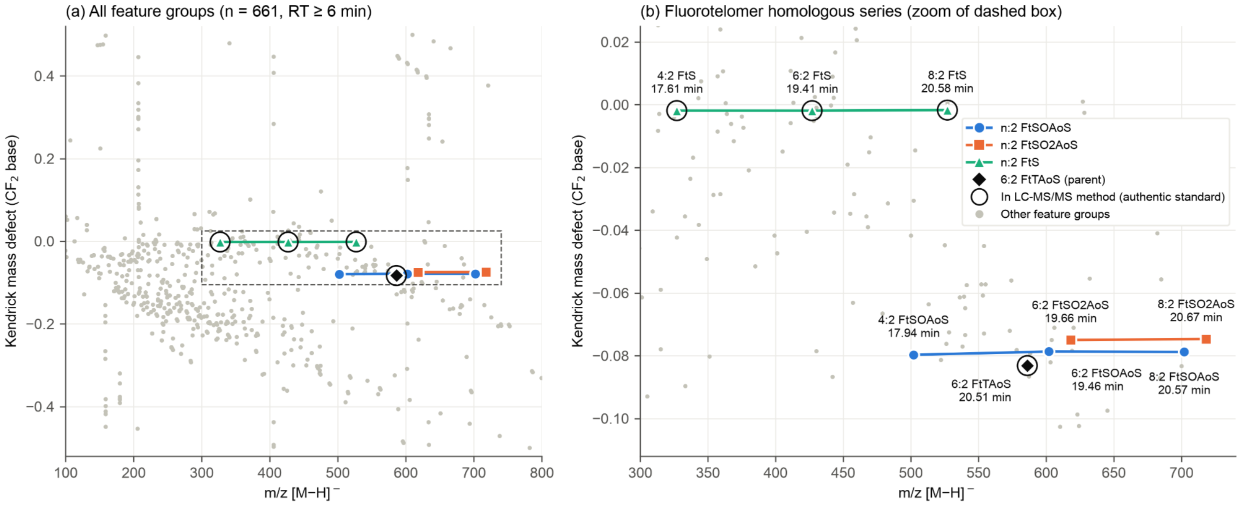


**Figure S7.** $CF_2$ Kendrick mass defect plot of all feature groups (negative ESI; Ansulite microcosms and pure 6:2 FtTAoS enrichment; RT ≥ 6 min). (a) All feature groups. (b) Detail of the fluorotelomer homologous series: $n$:2 FtSOAoS ($n = 4, 6, 8$), $n$:2 $FtSO_2AoS$ ($n = 6, 8$) and $n$:2 FtS ($n = 4, 6, 8$), with 6:2 FtTAoS for reference. Circles mark compounds in the targeted LC-MS/MS method. Members of a series share a KMD and are separated by $C_2F_4$ (99.9936 Da); labels give retention times, which increase with chain length.

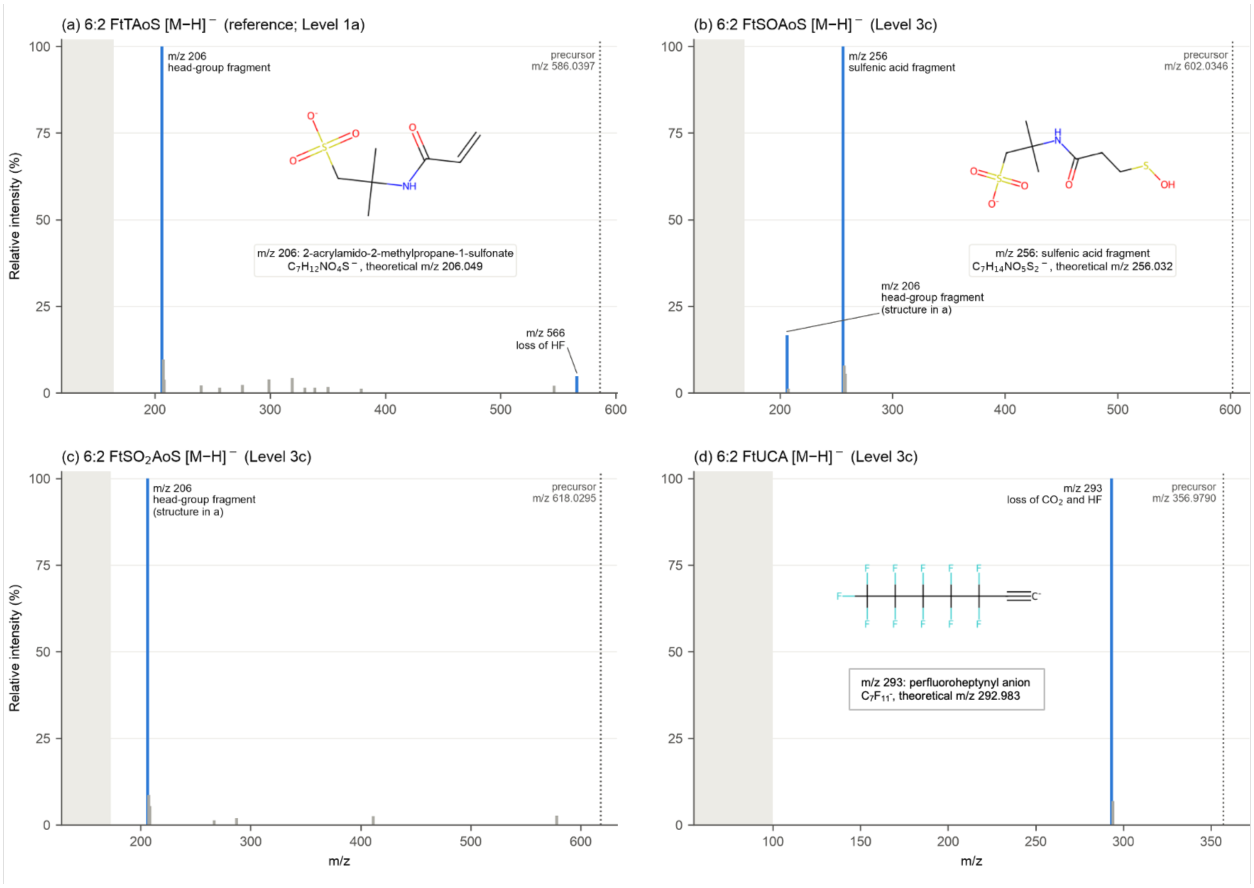



**Figure S8.** Representative MS2 spectra of (a) 6:2 FtTAoS (reference, Level 1a), (b) 6:2 FtSOAoS, (c) 6:2 $FtSO_2AoS$ and (d) 6:2 FtUCA, acquired by CID and detected in the linear ion trap at nominal mass (Ansulite microcosms and pure 6:2 FtTAoS enrichment; $m/z > 100$). Blue bars are assigned fragments; each proposed structure is drawn once, with its formula and theoretical *m/z*. Grey shading marks the region below the ion-trap low-mass cutoff, and the dotted line marks the precursor *m/z*.

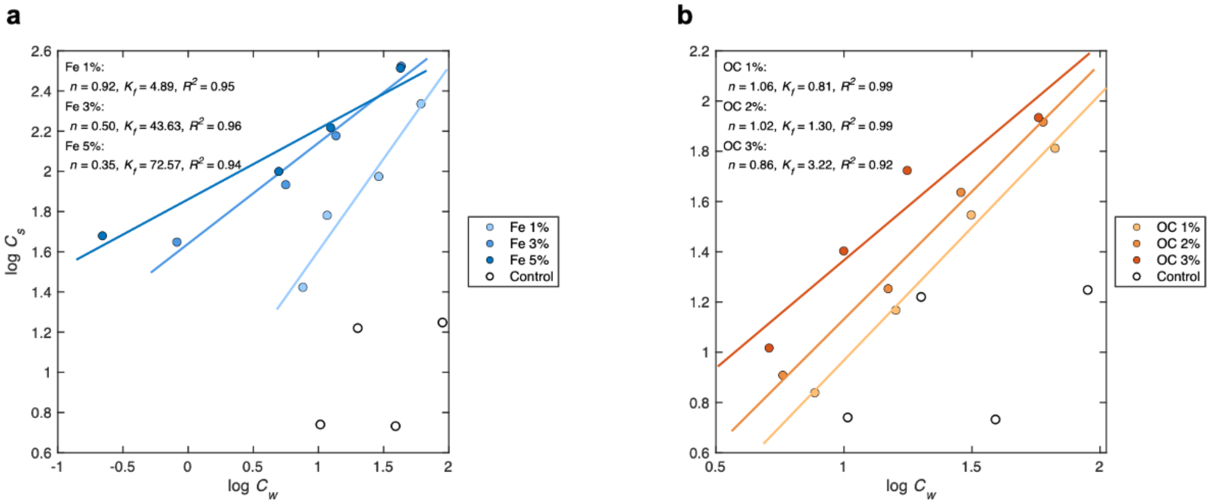


**Figure S9.** Freundlich sorption isotherms for the seven experimental conditions with varying Fe (1-5% Fe w/w; panel a) and OM ratios (1-3% OC w/w; panel b) including control (Sand 100% w/w; open circles in both panels). Log-log plots of equilibrium solid-phase 6:2 FtTAoS concentrations ($C_s$) versus aqueous concentrations ($C_w$) are shown along with linear regressions. Regression lines are shown for all conditions except the control, for which no fit is presented due to the low coefficient of determination ($R^2 = 0.23$). The Freundlich parameters ($K_f$ and $n$) and coefficients of determination ($R^2$) are reported for each panel. A summary of these parameters is provided in **Table S5**.

### Supporting Tables

**Table S1.** Ion compositions of diluted AFFFs.

| **Ion** | | **Synthetic freshwater[b]** | **Ansulite (150-fold diluted)** | **Peterson Bucket (150-fold diluted)** |
|---|---|---|---|---|
| **Anion[a] (mg/L)** | $Cl^-$ | 5.1 | 2.5±0.0 | 2.8±0.1 |
| | $F^-$ | 0 | 7.0±0.8 | 7.8±0.3 |
| | $NO_3^-$ | 4.5 | < iLOD[d] | < iLOD[d] |
| | $SO_4^{2-}$ | 31.7 | 77.9±9.1 | 6.5±0.4 |
| | $PO_4^{3-}$ | 1.5 | < iLOD[d] | < iLOD[d] |
| **Cation[a] (mg/L)** | $Na^+$ | 32.6 | 13.6±0.4 | 37.5±1.6 |
| | $Ca^{2+}$ | 30.1 | 1.9±1.0 | 0.7±0.8 |
| | $Mg^{2+}$ | 1.8 | 15.1±0.1 | < iLOD[d] |
| **DGBE[c] (g/L)** | | 0 | 1.1±0.1 | 1.7±0.4 |

[a]Measured with Dionex ICS-1100 (Ion chromatography; IC) following 0.22 μm filtration.
[b]Determined based on the synthetic freshwater recipe.
[c]Measured with Agilent 8890 GC coupled with a 5977B MS.
[d]Instrument limits of detection (iLOD) for $NO_3^-$, $PO_4^{3-}$, $Mg^{2+}$ are 1.25, 2.5, and 0.5 mg/L, respectively.

**Table S2.** Mineral salt medium composition.

| **Substance** | **Concentration (mmol/L)** |
| --- | --- |
| $(NH_4)_2SO_4$ | 5.00E+00 |
| $MgSO_4 \cdot 7H_2O$ | 4.07E+00 |
| $CaCl_2 \cdot 2H_2O$ | 1.02E-01 |
| Fe-Na EDTA | 1.36E-02 |
| $Na_2MoO_4 \cdot 2H_2O$ | 9.13E-03 |
| $K_2HPO_4$ | 1.30E+01 |
| $KH_2PO_4$ | 6.91E+00 |
| $FeSO_4 \cdot 7H_2O$ | 1.80E-03 |
| $ZnSO_4 \cdot 7H_2O$ | 1.39E-03 |
| $MnCl_2 \cdot 4H_2O$ | 5.05E-04 |
| $H_3BO_3$ | 2.42E-04 |
| $NiCl_2 \cdot 6H_2O$ | 4.20E-05 |
| $Na_2\text{-}EDTA \cdot 2H_2O$ | 8.56E-04 |
| $CoCl_2 \cdot 6H_2O$ | 3.85E-04 |
| $CuCl_2 \cdot 2H_2O$ | 2.94E-05 |

**Table S3.** Characteristics of peat used in this study.

| **Soil characteristics** | **Pahokee peat soil<br>(Catalog Number, 2BS103P)** |
| --- | --- |
| Organic carbon (%) | 46.9[a] |
| PZC (unitless) | 1.5-2.0[b] |
| Surface area ($m^2/g$) | 0.9[c] |
| Cation exchange capacity (eq/kg) | 2.0[d] |
| Fe content (% w/w) | 0.25±0.06[e] |
| Mg content (% w/w) | 0.29±0.07[e] |
| As, Ca, Cu, Mn, Ni, Zn content (% w/w) | <0.01[e] |
| Atomic ratio H:C (% w/w) | 8.32[a] |
| PFCAs (mg/g solid) | < iLOD[f] |
| PFSAs (mg/g solid) | < iLOD[f] |
| Total oxidizable precursors<br>(ΔPFCAs; mg/g solid) | < iLOD[f] |

[a]IHSS official website (http://www.humicsubstances.org/elements.html)
[b]Zhi and Liu, 2018[12]
[c]Pignatello, 1998[13]
[d]Droge and Goss, 2012[14]
[e]Extracted using AAO method[15]
[f]Instrumental limit of detection; Table S7

**Table S4.** Characteristics of environmental solids used for $K_d$ value measurements of PFAS precursors by Barzen-Hanson *et al.*, 2017[2] and Nguyen *et al.*, 2020.[16]

| Soil no. | pH | % OC | % N | C/N ratio | CEC (meq/100 g) | ECEC (meq/100 g) | AEC (meq/100 g) | % clay | % sand | % silt |
|---|---|---|---|---|---|---|---|---|---|---|
| A1 | 5.1 | 1.5 | 0.13 | 13 | 14 ± 0.59 | 6.8 ± 0.68 | 0.20 | 22 | 6.3 | 71 |
| A2 | 5.5 | 0.12 | 0.02 | 6.8 | 22 ± 4.2 | 17 ± 2.2 | 0.58 | 26 | 10 | 64 |
| A3 | 5.1 | 2.3 | 0.20 | 13 | 17 ± 3.1 | 5.1 ± 0.56 | 1.2 | 48 | 14 | 39 |
| A4 | 5.0 | 7.7 | 0.43 | 21 | 36 ± 3.6 | 5.7 ± 0.80 | 2.2 | 18 | 37 | 45 |
| A5 | 5.0 | 1.0 ± 0.19 | 0.084 ± 0.0087 | 12 ± 1.1 | 16 ± 1.6 | 7.5 ± 0.44 | 0.28 | 23 ± 3.2 | 4.8 ± 0.29 | 72 ± 3.0 |
| A6 | 5.2 | 0.098 | 0.004 | 30 | 16 ± 1.5 | 10 ± 3.4 | 0.33 | 24 | 3.6 | 73 |
| B1 | 7.5 | 0.70 | 0.19 | 6.32 | 41.40 | - | - | 65.60 | 16.90 | 17.50 |
| B2 | 6.8 | 0.37 | 0.09 | 7.00 | 7.10 | - | - | 24.20 | 48.90 | 27.00 |
| B3 | 6.2 | 0.08 | 0.02 | 3.50 | 8.00 | - | - | 38.38 | 51.44 | 10.17 |
| B4 | 7.7 | 0.25 | 0.07 | 37.71 | 4.80 | - | - | 17.00 | 46.00 | 37.00 |
| B5 | 7.4 | 2.23 | 0.07 | 20.00 | 29.60 | - | - | 52.50 | 39.80 | 7.70 |
| B6 | 7.7 | 4.90 | 0.27 | 34.00 | 21.63 | - | - | 19.00 | 70.00 | 11.00 |
| B7 | 7.7 | 0.13 | 0.05 | 89.40 | 7.80 | - | - | 18.50 | 48.90 | 32.60 |

| | | | | | | | | | | |
|---|---|---|---|---|---|---|---|---|---|---|
| B8 | 7.5 | 0.40 | 0.07 | 10.71 | 2.28 | - | - | 5.00 | 93.00 | 1.00 |
| B9 | 7.1 | 1.19 | 0.07 | 14.14 | 17.42 | - | - | 35.09 | 48.86 | 16.05 |
| B10 | 6.4 | 0.17 | 0.04 | 5.00 | 16.54 | - | - | 56.71 | 29.38 | 13.90 |

**Table S5.** Freundlich parameters ($K_f$ and $n$) and coefficients of determination ($R^2$) are reported in **Figure S9**.

| **Solids** | $K_f$ **(μg/kg*(μg/L)**$^{-n}$**)** | $n$ | $R^2$ |
|---|---|---|---|
| Control | 2.99 | 0.35 | 0.23 |
| Fe 1% | 4.89 | 0.92 | 0.95 |
| Fe 3% | 43.63 | 0.5 | 0.96 |
| Fe 5% | 72.57 | 0.35 | 0.94 |
| OC 1% | 0.81 | 1.06 | 0.99 |
| OC 2% | 1.3 | 1.02 | 0.99 |
| OC 3% | 3.22 | 0.86 | 0.92 |

**Table S6.** LC-MS/MS analytical method and gradient for PFAS measurements.

| | | | |
|---|---|---|---|
| **Analytical column**[a] | | 1.8-μm Zorbax Eclipse XDB-C18, 4.6×50 mm<br>(Agilent Technologies, Santa Clara, CA) | |
| **Delay column** | | InfinityLab PFC Delay Column, 4.6×30 mm (Agilent Technologies) | |
| **Gradient profile** | | | |
| **Time (min)** | **% of A<br>(5 mM ammonium acetate[b] in LC-MS grade $H_2O$[c])** | **% of B<br>(5 mM ammonium acetate[b] in LC-MS grade methanol[d])** | **Flow rate (mL/min)** |
| 0 | 95 | 5 | 0.4 |
| 2 | 95 | 5 | 0.4 |
| 4 | 45 | 55 | 0.4 |
| 10 | 10 | 90 | 0.4 |
| 11.5 | 10 | 90 | 0.4 |
| 12 | 95 | 5 | 0.4 |
| 15 | 95 | 5 | 0.4 |

[a]Column temperature was set to 40°C
[b]MilliporeSigma, Burlington, MA
[c]Fisher Scientific, Waltham, MA
[d]Honeywell, Charlotte, NC

**Table S7.** PFAS analyte list and internal standard details. Calibration ranges of all compounds were 0.2-10 μg/L with 8 calibration points ($R^2$>0.99).

| Chemical | Acronym | Neutral molecular formula | Internal standard | iLOD[a] (μg/L) | iLOQ[b] (μg/L) | Quantitative transition (*m/z*) | Fragmentor voltage (V) | Collision energy (V) |
| --- | --- | --- | --- | --- | --- | --- | --- | --- |
| Perfluorobutanoate | PFBA | $C_4HO_2F_7$ | $^{13}C_4$-PFBA | 0.008 | 0.025 | 213→169 | 50 | 2 |
| Perfluoropentanoate | PFPeA | $C_5HO_2F_9$ | $^{13}C_3$-PFPeA | 0.004 | 0.014 | 263→219 | 60 | 2 |
| Perfluorohexanoate | PFHxA | $C_6HO_2F_{11}$ | $^{13}C_2$-PFHxA | 0.001 | 0.005 | 313→269 | 80 | 2 |
| Perfluoroheptanoate | PFHpA | $C_7HO_2F_{13}$ | $^{13}C_4$-PFHpA | 0.004 | 0.013 | 363→319 | 80 | 2 |
| Perfluorooctanoate (linear) | PFOA | $C_8HO_2F_{15}$ | $^{13}C_4$-PFOA | 0.008 | 0.027 | 413→369 | 80 | 3 |
| Perfluorononanoate | PFNA | $C_9HO_2F_{17}$ | $^{13}C_5$-PFNA | 0.008 | 0.027 | 463→419 | 80 | 2 |
| Perfluorodecanoate | PFDA | $C_{10}HO_2F_{19}$ | $^{13}C_2$-PFDA | 0.003 | 0.011 | 513→469 | 56 | 4 |
| Perfluorobutanesulfonate | PFBS | $C_4HO_3SF_9$ | $^{18}O_2$-PFBS | 0.019 | 0.062 | 299→99 | 120 | 70 |
| Perfluoropentanesulfonate | PFPeS | $C_5HO_3SF_{11}$ | $^{18}O_2$-PFBS | 0.006 | 0.020 | 349→80 | 128 | 40 |
| Perfluorohexanesulfonate | PFHxS | $C_6HO_3SF_{13}$ | $^{18}O_2$-PFHxS | 0.016 | 0.053 | 399→80 | 125 | 80 |
| Perfluoroheptanesulfonate | PFHpS | $C_7HO_3SF_{15}$ | $^{18}O_2$-PFHxS | 0.013 | 0.044 | 449→80 | 78 | 80 |
| Perfluorooctanesulfonate (linear) | PFOS | $C_8HO_3SF_{17}$ | $^{13}C_4$-PFOS | 0.056 | 0.186 | 499→80 | 122 | 80 |
| Perfluorononanesulfonate | PFNS | $C_9HO_3SF_{19}$ | $^{13}C_4$-PFOS | 0.003 | 0.011 | 549→80 | 122 | 80 |
| Perfluorodecanesulfonic acid | PFDS | $C_{10}HO_3SF_{21}$ | $^{13}C_4$-PFOS | 0.002 | 0.007 | 599→80 | 122 | 80 |
| 6:2 Fluorotelomer thioether amido sulfonate | 6:2 FtTAoS | $C_{15}H_{18}F_{13}NO_4S_2$ | $^{13}C_4$-PFOA | 0.001 | 0.004 | 586→206 | 190 | 40 |
| 6:2 Fluorotelomersulfonic acid | 6:2 FtS | $C_8H_5F_{13}O_3S$ | $^{13}C_2$-6:2 FtS | 0.007 | 0.022 | 427→407 | 140 | 25 |
| N-dimethyl ammonio propyl perfluorohexane sulfonamide | AmPr-FHxSA | $C_{11}H_{13}F_{13}N_2O_2S$ | $^{13}C_4$-PFOS | 0.001 | 0.003 | 485→85 | 135 | 30 |
| Perfluorohexanesulfonamide | FHxSA | $C_6H_2F_{13}NO_2S$ | $^{13}C_4$-PFOS | 0.001 | 0.004 | 398→78 | 125 | 36 |

[a]Instrument limit of detection
[b]Instrument limit of quantification

**Table S8.** LTQ-Orbitrap-XL instrument parameters used for HRMS suspect screening.

| **Parameter** | **Value** |
| --- | --- |
| Facility/Location | QB3 Mass Spectrometry Facility, UC Berkeley |
| Instrument | LTQ-Orbitrap-XL (Thermo Fisher Scientific) |
| Ionization mode | Electrospray ionization (ESI), negative |
| Source voltage (kV) | 3.20 |
| Capillary voltage (V) | -10 |
| Tube lens (V) | -80 |
| Capillary temperature (°C) | 290 |
| Sheath gas flow (arb) | 45 |
| MS1 scan range ($m/z$) | 50-1000 |
| MS1 resolving power | 60,000 (FWHM at $m/z$ 400) |
| MS1 AGC target | $5 \times 10^5$ |
| MS1 maximum injection time (ms) | 400 |
| MS2 acquisition mode | Data-dependent acquisition |
| MS2 precursor selection | Top 8 most intense precursor ions per MS1 scan |
| MS2 fragmentation method | CID |
| MS2 normalized collision energy | 34, fixed for all precursor ions and not compound-optimized |
| MS2 isolation width (Da) | 3 |
| MS2 minimum signal threshold | 20,000 |
| MS2 activation time (ms) | 30 |
| Accepted charge states | 1-3 permitted during acquisition; interpreted PFAS precursor ions were primarily singly charged |
| Dynamic exclusion repeat count | 1 |
| Dynamic exclusion duration (s) | 30 |
| Lock mass, negative mode ($m/z$) | 112.985628 |
| LC-MS divert-to-source window (min) | 5-25 |
| Total run time (min) | 40 |

**Table S9.** Tentative HRMS annotations for 6:2 FtTAoS and selected transformation-product candidates.

| Compound | Formula | Theoretical *m/z* | Observed *m/z* | Mass error (ppm) | Confidence level | Consistent fragments (nominal *m/z*) | Homologues detected |
|---|---|---|---|---|---|---|---|
| 6:2 FtTAoS | $C_{15}H_{17}F_{13}NO_4S_2^-$ | 586.0397 | 586.0384 | -2.2 | 1a (targeted LC-MS/MS) | 206 AMPS anion; 566 $[M-H-HF]^-$ | - |
| 4:2 FtSOAoS | $C_{13}H_{17}F_9NO_5S_2^-$ | 502.041 | 502.0403 | -1.4 | 3c | 256 sulfenic acid fragment; 206 AMPS anion | 6:2, 8:2 |
| 6:2 FtSOAoS | $C_{15}H_{17}F_{13}NO_5S_2^-$ | 602.0346 | 602.0331 | -2.5 | 3c | 256 sulfenic acid fragment; 206 AMPS anion | 4:2, 8:2 |
| 8:2 FtSOAoS | $C_{17}H_{17}F_{17}NO_5S_2^-$ | 702.0282 | 702.0266 | -2.3 | 3c | 256 sulfenic acid fragment; 206 AMPS anion | 4:2, 6:2 |
| 6:2 $FtSO_2AoS$ | $C_{15}H_{17}F_{13}NO_6S_2^-$ | 618.0295 | 618.0282 | -2.2 | 3c | 206 AMPS anion | 8:2 (4:2 trace) |
| 8:2 $FtSO_2AoS$ | $C_{17}H_{17}F_{17}NO_6S_2^-$ | 718.0231 | 718.0213 | -2.5 | 3c | 206 AMPS anion; 678 $[M-H-2HF]^-$ | 6:2 |
| 4:2 FtS | $C_6H_4F_9O_3S^-$ | 326.9743 | 326.9737 | -1.9 | 3c (HRMS); in LC-MS/MS method 1a | 307 $[M-H-HF]^-$ | 6:2, 8:2 |
| 6:2 FtS | $C_8H_4F_{13}O_3S^-$ | 426.9679 | 426.9672 | -1.8 | 3c (HRMS); in LC-MS/MS method 1a | 407 $[M-H-HF]^-$ | 4:2, 8:2 |
| 8:2 FtS | $C_{10}H_4F_{17}O_3S^-$ | 526.9615 | 526.9606 | -1.7 | 3c (HRMS); in LC-MS/MS method 1a | 507 $[M-H-HF]^-$ | 4:2, 6:2 |
| 6:2 FtUCA | $C_8HF_{12}O_2^-$ | 356.979 | 356.9784 | -1.8 | 3c | 293 $[M-H-CO_2-HF]^-$ | - |

Level 1a denotes confirmation by targeted LC–MS/MS using authentic standards, whereas Level 3c denotes tentative HRMS annotation. No standard-confirmed HRMS identification is claimed. Fragments are those with $\geq$ 5% relative intensity in $\geq$ 30% of pooled MS2 scans. Confidence levels follow Charbonnet et al. (2022).[5] 4:2 $FtSO_2AoS$ (*m/z* 518.0359, $\approx$ 18.2 min) was seen only below the detection threshold and is not reported.

**Table S10.** Integrated HRMS MS1 peak areas (arbitrary units) for 6:2 FtTAoS and selected Level 3 tentative PFAS candidates in Ansulite AFFF microcosms and the pure 6:2 FtTAoS enrichment culture. Microcosm values are mean ± standard deviation ($n = 3$); enrichment-culture values are single measurements ($n = 1$ per timepoint). ND indicates no reportable feature met the prespecified screening criteria and does not mean zero concentration**.**

| **Compound** | **Ansulite AFFF microcosms** | | | | **Pure 6:2 FtTAoS enrichment culture** | |
| --- | --- | --- | --- | --- | --- | --- |
| | **Day 0, Abiotic** | **Day 0, Biotic** | **Day 308, Abiotic** | **Day 308, Biotic** | **Day 1** | **Day 32** |
| 6:2 FtTAoS | $(5.98 ± 0.42) × 10^6$ | $(4.81 ± 0.08) × 10^6$ | $(7.82 ± 0.03) × 10^6$ | $(3.84 ± 0.17) × 10^5$ | $5.20 × 10^5$ | ND |
| 6:2 FtSOAoS | $(5.17±0.412) × 10^7$ | $(4.22 ±0.15) × 10^7$ | $(4.58 ± 0.66) × 10^7$ | $(3.37 ±0.24) × 10^7$ | $7.94 × 10^4$ | ND |
| 6:2 $FtSO_2AoS$ | $(7.89 ±0.51) × 10^6$ | $(6.05 ±0.19) × 10^6$ | $(7.31±0.11) × 10^6$ | $(1.42 ±0.03) × 10^7$ | $6.04 × 10^3$ | $2.79 × 10^5$ |
| 6:2 FtUCA | $(2.93 ±0.26) × 10^5$ | $(1.72 ±0.13) × 10^5$ | $(3.96 ±0.36) × 10^5$ | ND | ND | ND |
| 6:2 FtS | $(1.81 ±0.08) × 10^7$ | $(1.31 ±0.06) × 10^7$ | $(1.53±0.16) × 10^7$ | $(1.52 ±0.05) × 10^7$ | $4.25 × 10^4$ | $6.21 × 10^5$ |
| 4:2 FtSOAoS | $(7.36 ± 0.22) × 10^4$ | $(5.03 ± 0.28) × 10^4$ | $(5.49 ± 0.50) × 10^4$ | $3.20 × 10^4$ (1/3) | ND | ND |
| 8:2 FtSOAoS | $(1.18 ± 0.09) × 10^5$ | $(6.35 ± 0.57) × 10^4$ | $(2.26 ± 0.38) × 10^5$ | $(1.83 ± 0.09) × 10^5$ | ND | ND |
| 8:2 $FtSO_2AoS$ | ND | ND | $2.52 × 10^4$ (1/3) | $(6.71 ± 0.92) × 10^4$ | ND | ND |
| 4:2 FtS | $(4.69 ± 0.11) × 10^5$ | $(2.79 ± 0.38) × 10^5$ | $(2.87 ± 0.29) × 10^5$ (2/3) | $(2.87 ± 0.01) × 10^5$ | ND | ND |
| 8:2 FtS | $(6.18 ± 0.59) × 10^4$ | ND | $(5.58 ± 0.48) × 10^4$ | $(3.38 ± 0.63) × 10^4$ | ND | ND |

**Table S11.** A list of acronyms.

| Abbreviation | Definition |
| --- | --- |
| 6:2 FTAB | 6:2 fluorotelomer sulfonamide alkylbetaine |
| 6:2 FtS | 6:2 fluorotelomer sulfonate |
| 6:2 FtTAoS (Lodyne) | 6:2 fluorotelomer thioether amido sulfonate |
| AFFF | Aqueous film-forming foam |
| AmPr-FHxSA | *N*-dimethylaminopropyl perfluorohexane sulfonamide |
| ATP | Adenosine triphosphate |
| DDA | Data-dependent acquisition |
| DGBE | Diethylene glycol monobutyl ether |
| ECF | Electrochemical fluorination |
| ESI | Electrospray ionization |
| Fe | Iron |
| FHxSA | Perfluorohexane sulfonamide |
| GC-MS | Gas chromatography–mass spectrometry |
| GC-TCD | Gas chromatography–thermal conductivity detector |
| HRMS | High-resolution mass spectrometry |
| IC | Ion chromatography |
| $K_d$ | Distribution coefficient |
| $K_f$ | Freundlich sorption coefficient |
| LC-MS/MS | Liquid chromatography–tandem mass spectrometry |
| MS1 | Full-scan mass spectrum |
| MS2 | Fragmentation mass spectrum |
| OM | Organic matter |
| PFAAs | Perfluoroalkyl acids |
| PFAS | Per- and polyfluoroalkyl substances |
| PFCAs | Perfluorocarboxylic acids |
| PFSAs | Perfluorosulfonic acids |
| PFHxA | Perfluorohexanoic acid |
| PFHxS | Perfluorohexanesulfonic acid |
| PZC | Point of zero charge |
| RLU | Relative light units |
| SPE | Solid-phase extraction |
